# ZAvrs: Crystal structures of *Zymoseptoria tritici* avirulence effectors define two new fungal effector families

**DOI:** 10.64898/2026.12.07.771859

**Authors:** Nuren Tasneem, Emily M. Cross, Erin H. Hill, Anne Genissel, Marc-Henri Lebrun, Cyrille Saintenac, Andrea Sanchez-Vallet, Andrew Milgate, Peter S. Solomon, Simon J. Williams

## Abstract

Phytopathogenic fungi secrete effector proteins to colonise their hosts. Despite their importance in virulence, some effectors are recognised by plant immune receptors, leading to host immunity. These subset of effectors are termed avirulence (Avr) proteins. Due to rapid sequence diversification, homology between effectors is often only apparent when comparing their three-dimensional structure. Analyses of such structures allows categorisation of seemingly unrelated proteins, based on amino-acid sequences, into defined sets of structural families. *Zymoseptoria tritici*, the causative agent of Septoria tritici blotch (STB), secretes hundreds of putative effectors during infection of wheat. To date, five recognised Avr proteins have been identified, but their structures are unknown. Here we report crystal structures of three avirulence effectors – Avr3D1, AvrStb16q and AvrStb6. Despite sharing less than 30% amino acid sequence identity, Avr3D1 and AvrStb16q share a novel, disulfide-stabilised, β-rich fold, which we define as the ZAvr1 fold. By mapping sequence polymorphisms onto the Avr3D1 structure, we reveal that residues under diversifying selection are located on a single concave face carrying most of the protein’s negative charge; a property that is relevant to its progressive loss of recognition by wheat carrying *Stb7*. AvrStb6 is composed of two disulfide-rich domains in a tandem arrangement that is unique to known fungal avirulence effectors and heads another structural family we designate as ZAvr2. Using structure prediction, we demonstrate a structural similarity between AvrStb6 and AvrStb20q. Together, ZAvr1 and 2 account for four of the five known avirulence effectors in *Z. tritici*. Through clustering the predicted structures of 579 candidate effectors from *Z. tritici*, we provide a comprehensive overview of the effector repertoire, and suggest ZAvr1 family to be restricted to *Z. tritici* and its sister species, and ZAvr2 to *Zymoseptoria species*. Collectively, these results provide a structural framework for understanding how wheat recognises *Z. tritici*, and how the pathogen escapes recognition.

**Author Summary:** Septoria tritici blotch (STB) is the most damaging foliar disease of wheat in Europe, and the Stb resistance genes deployed against it have proved to be short-lived. These resistance genes encode cell-surface receptors that detect avirulence effectors secreted into the leaf apoplast, yet none of those effectors had been experimentally characterised. We determined crystal structures of three such avirulence effectors (Avrs) from the causal pathogen, *Zymoseptoria tritici*. Two Avrs adopt a shared fold despite minimal sequence identity, and a third has a tandem disulfide-rich architecture otherwise seen in spider and scorpion venoms. Together they define two new fungal effector families. Our structure-based survey of the secretome shows that while most *Z. tritici* effectors fall into folds already described in other fungi, these two families do not. By mapping natural variation onto one of these structures, we show that residues under diversifying selection converge on a single surface of the protein – a finding made possible by the experimental structure determined in this study.

## Introduction

During infection, fungal phytopathogens secrete effector proteins that manipulate host physiology and innate immunity to promote colonisation, and in some cases act on competing microbes in the host environment [1]. Many of these effectors are small, cysteine-rich and rapidly diversifying, leaving them with little detectable sequence similarity to each other or to proteins of known function [1,2]. Structural characterisation of fungal effectors has changed this view. Effectors that appear unrelated in sequence often share a common three-dimensional core, allowing them to be grouped into a comparatively small number of structural families [2]. Accurate structure prediction, combined with fast structural comparison, has extended this approach to entire effector repertoires, and surveys across more than 20 fungal species indicate that effectomes are built largely from a limited set of recurring folds [3,4]. Because protein function is largely determined by structure, such classification offers a route to functional characterisation, by constraining possible biochemical activities, candidate host targets and sites of action that sequence comparison alone leaves hidden [2]. Since effectors act at defined stages of infection, these hypotheses translate directly into testable models of how a pathogen infects its host. However, current structural surveys rest almost entirely on predicted models of varying confidence, meaning experimentally determined structures are essential to validate the predicted folds and advance structure prediction by providing new sources of training data.

Among secreted effectors, avirulence (Avrs) genes are specifically recognised by host immune receptors encoded by resistance (R) genes, including intracellular nucleotide-binding leucine-rich repeat receptors (NLRs) and cell-surface receptor-like proteins and kinases (RLPs/RLKs). Recognition triggers immune defence responses in the plant, placing avirulence effectors under strong diversifying selection, leading to sequence changes that abolish recognition and restore virulence. Recognition is not always all-or-nothing, as natural variants of some Avrs trigger a continuous range of resistance, making the phenotype quantitative rather than qualitative [5–8]. Understanding how particular polymorphisms produce these outcomes requires knowing where amino acids are located on the folded protein. Experimental structure determination is therefore needed to resolve the surface detail on which recognition depends.

The fungal pathogen *Zymoseptoria tritici* causes Septoria tritici blotch (STB), the most damaging foliar disease of wheat in temperate regions, frequently overcoming deployed *Stb* resistance genes within a few growing seasons [9,10]. *Z. tritici* colonises wheat leaves exclusively through the apoplast, and maintains a prolonged symptomless phase before the onset of necrosis [11]. Of the hundreds of effectors it secretes, only ∼50 have been characterised to any extent, and just two families have been identified structurally [11]. This includes the MgLysM effectors; a class of LysM domain-containing proteins that function to ‘hide’ infection by preventing chitin-induced plant immune responses [12,13], and the killer toxin effectors Zt-KP4-1 and Zt-KP6-1, which are structurally similar to toxins secreted by the maize fungal pathogen, *Ustilago maydis* [14]. To date, only five *Avr* genes (*AvrStb6*, *Avr3D1*, *AvrStb16q*, *AvrStb20q* and *AvrStb9*) and three *Stb* genes (*Stb6*, *Stb16q* and *Stb15*) have been cloned for this pathosystem [6,8,15–20]. Four of the five Avr proteins are small and cysteine-rich with no known functional domains. Some of these genes lie in the most dynamic parts of a highly plastic genome, and both AvrStb6 and Avr3D1 are highly polymorphic across field populations of *Z. tritici* [6,15]. These Avrs are recognised by hosts and recognition can prevent successful stomatal penetration [11]. To-date, only two Avr-Stb receptor pairs are known and induce qualitative immune responses in the plant. This includes AvrStb6 recognition by the wall-associated kinase (WAK) Stb6, and AvrStb16q recognition by the cysteine-rich receptor-like kinase (CRK) Stb16q [17,18]. Avr3D1 is recognised by wheat carrying *Stb7*, which has not been cloned, and triggers a quantitative response [7].

Despite the agricultural importance of *Z. tritici*, none of the Avr proteins have been structurally characterised and their function remains unknown, alongside any potential structural basis explaining host recognition and evasion. Their sequences resemble no known fungal effector and carry no recognisable domain or motif, so it has not been possible to place them in the context of existing effector folds, nor understand how they compare to the *Z. tritici* effector repertoire. Here we report crystal structures of three *Z. tritici* avirulence effectors: Avr3D1, AvrStb16q and AvrStb6. Despite sharing only 26% sequence identity, Avr3D1 and AvrStb16q adopt the same disulfide-stabilised β-rich fold, which we define as ZAvr1. We found the AvrStb6 structure composed of two disulfide-rich domains, one of which is a cystine knot. AvrStb6 thereby represents a tandem arrangement not previously described in a fungal effector. Structural searches of the IPO323 secretome place AvrStb6 in a second family, ZAvr2, whose members include AvrStb20q. We used the Avr3D1 structure to map residues known to be under diversifying selection and relate them to the graded avirulence phenotypes of natural isoforms. Finally, we cluster the predicted structures of all 579 candidate effectors of the *Z. tritici* isolate IPO323 to place both ZAvr families within the structural landscape of this effectome. Taken together, these results provide the first structural map of the avirulence effector repertoire of this major wheat pathogen.

## Results

### Avr3D1 and AvrStb16q share conserved structural features despite limited sequence identity

To gain structural and functional insights into Avr effectors from *Z. tritici*, we produced these proteins recombinantly for structure determination using X-ray crystallography. Avr3D1 was produced using the Shuffle-CyDisCo *E. coli* co-expression system [21]. AvrStb16q was produced via secretion using a baculovirus-insect cell expression system [22], followed by extraction and purification from the cell culture supernatant. Both the effectors were purified by affinity and size-exclusion chromatography to homogeneity, as assessed by SDS-PAGE and intact mass spectrometry (S1 Fig). Diffraction-quality, single crystals were obtained for each effector using vapour diffusion approaches combined with sparse matrix screening (S1 Table). Following diffraction, structures were solved by molecular replacement using Alphafold3 models [23]. Data processing and refinement statistics for each structure are listed in S2 Table, with final protein models deposited in the Protein Data Bank Japan (PDBj) under the accession codes: pdb_000047XS, pdb_000047YH, and pdb_000048GS.

At atomic resolution (∼1 Å), AvrStb16q was composed of a three-stranded antiparallel β-sheet containing two β-hairpins and four disulfide bonds (Fig 1a). Two loop regions were identified, one at each terminus of the protein. Due to intrinsic flexibility and a lack of crystal contacts, the very N-terminal amino acids (aa) between residues 22-27 could not be modelled into the electron density. The Avr3D1 crystal diffracted to 1.6 Å and like AvrStb16q, features a three-stranded antiparallel β-sheet, two β-turns and four disulfide bonds (Fig 1b). The full mature protein was modelled in the electron density, including an additional three residues (GPM) leftover from the N-terminal 3C protease recognition site.

**Fig 1.**
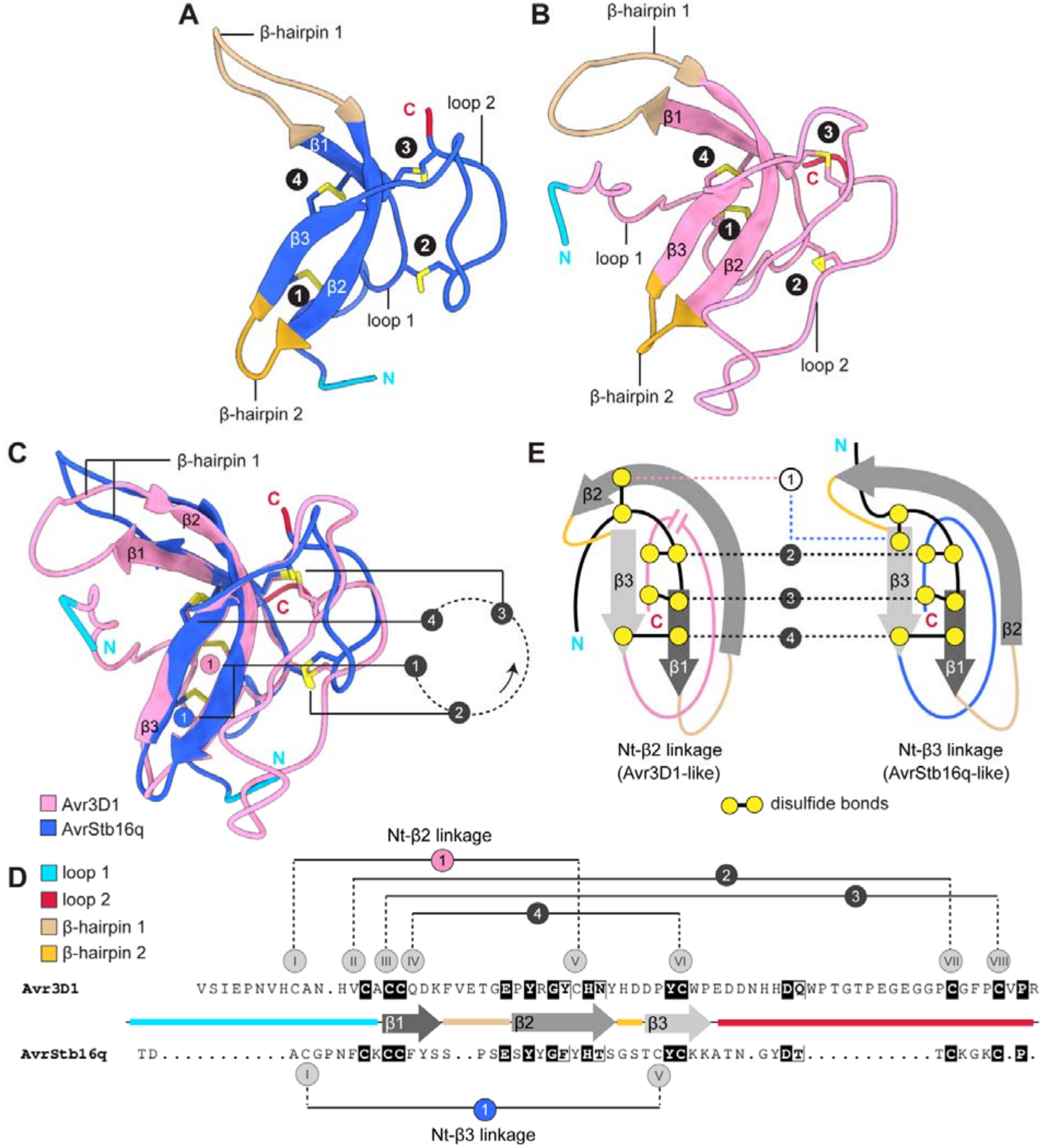
Crystal structures of Avr3D1 and AvrStb16q demonstrate that they share a common fold with a variable first disulfide. Crystal structures of **(A)** AvrStb16q (1.04 Å) and **(B)** Avr3D1 (1.6 Å). The N and C termini are marked in cyan and red respectively with loops 1 and 2 labelled. β-hairpin 1 is coloured in tan and β-hairpin 2 in gold. Disulfide bonds are shown as yellow sticks and numbered as in **(C, D)**. **(C)** Superposition of Avr3D1 (pink) and AvrStb16q (blue). The grey arrow at the top shows that β-hairpin 1 is oriented differently in the two structures. The dashed arrow shows the sequential arrangement of disulfides 1–4 around the fold. Disulfide 1 sits in a different position in each protein, so it is labelled per protein (pink, Avr3D1; blue, AvrStb16q). **(D)** Structure-based sequence alignment of Avr3D1 and AvrStb16q obtained from FoldMason visualised using ESPript. Identical residues are shown in white on black and similar residues are boxed. Cysteines are numbered I–VIII in the order of their appearance in the sequence. Disulfide connectivity is shown above the alignment for Avr3D1 and below it for AvrStb16q. The two proteins share disulfides 2–4 (II–VII, III–VIII and IV–VI). Disulfide 1 linkage differs in the two effectors: it links loop 1 to β2 in Avr3D1 (Nt-β2 linkage) but to β3 in AvrStb16q (Nt-β3 linkage). The secondary structure elements common to both proteins are shown between the two sequences, coloured as shown in the key. **(E)** Topology diagrams of the Nt-β2 (Avr3D1-like, left) and Nt-β3 (AvrStb16q-like, right) disulfide arrangements. β-strands are drawn as arrows and disulfide bonds as yellow circles linked by a black line. Dotted lines label equivalent disulfides across both the arrangements. β-hairpins 1 and 2 are coloured as in **(B)**, and loop 2 is coloured by protein. The break (//) in the Avr3D1 loop 2 shows that the loop is longer than drawn.

The most striking observation that arose from solving the crystal structures was the structural similarity between AvrStb16q and Avr3D1. Despite only 26% amino acid sequence identity, the superimposed structures displayed strong overlap between their secondary structure elements (Fig 1c). This is further reflected in the structure-guided sequence alignment of the two effectors generated using *FoldMason*, which aligns residues by their local structural environment rather than by sequence similarity (Fig 1d). In this alignment, the two effectors share a 46.6% similarity score [24]. The eight cysteines found in both proteins share the same Cys-pairing pattern: I-V, II-VII, III-VIII, IV-VI. All disulfide bonds, except for the first (I-V), maintain the same pattern of connectivity across the secondary structure elements present in these two proteins (Fig 1c-e). In Avr3D1, the I-V disulfide bond connects the N-terminus to the β2 strand, whereas in AvrStb16q the I-V bond connects the N-terminus to the β3 strand (Fig 1d, e). This changes the mode by which the flexible N-terminus links to the β-stranded core in each of these structures. The second (II-VII) disulfide bond directly connects the N- and C-termini of the proteins. The third (III-VIII) disulfide bond links the β1 strand with the C-terminus. The fourth disulfide bond (IV-VI) staples the β1 and β3 strands in both the effectors, causing the central β2 strand to curve and form a β-bulge. This central β-bulge stands out as a conserved, defining feature of this fold, alongside the sequential, cyclic arrangement and bonding pattern of the four disulfide bonds.

### Avr3D1 and AvrStb16q define a new effector family – ZAvr1

With a shared architecture identified for Avr3D1 and AvrStb16q, we next sought to uncover the similarity of this fold to other proteins. As disulfide bonds provide the underlying framework for an overall three-dimensional architecture, effector protein folds are often defined by their disulfide bonding patterns and cysteine-spacing motifs [2,25]. However, searches for Avr3D1 and AvrStb16q using InterProScan [26] returned no hits with similar disulfide bonding pattern or any other sequence motifs. To identify proteins with structural similarity to this fold, the crystal structures of both Avr3D1 and AvrStb16q were used as search models in the *Foldseek* and *DALI* servers [27,28]. *Foldseek* searches using 3Di/AA and TM-align algorithms against the Protein Data Bank (PDB) scored poor E-values revealing no clear hits with known experimental structures. Using DALI, we identified several hits from the PDB for both structures. While the z-scores for these were relatively low (≤ 3.0), intriguingly, the top hit for both AvrStb16q and Avr3D1 was a reported antifungal protein, NFAP2, produced by the fungus *Aspergillus fischeri* (Fig 2a).

**Fig 2.**
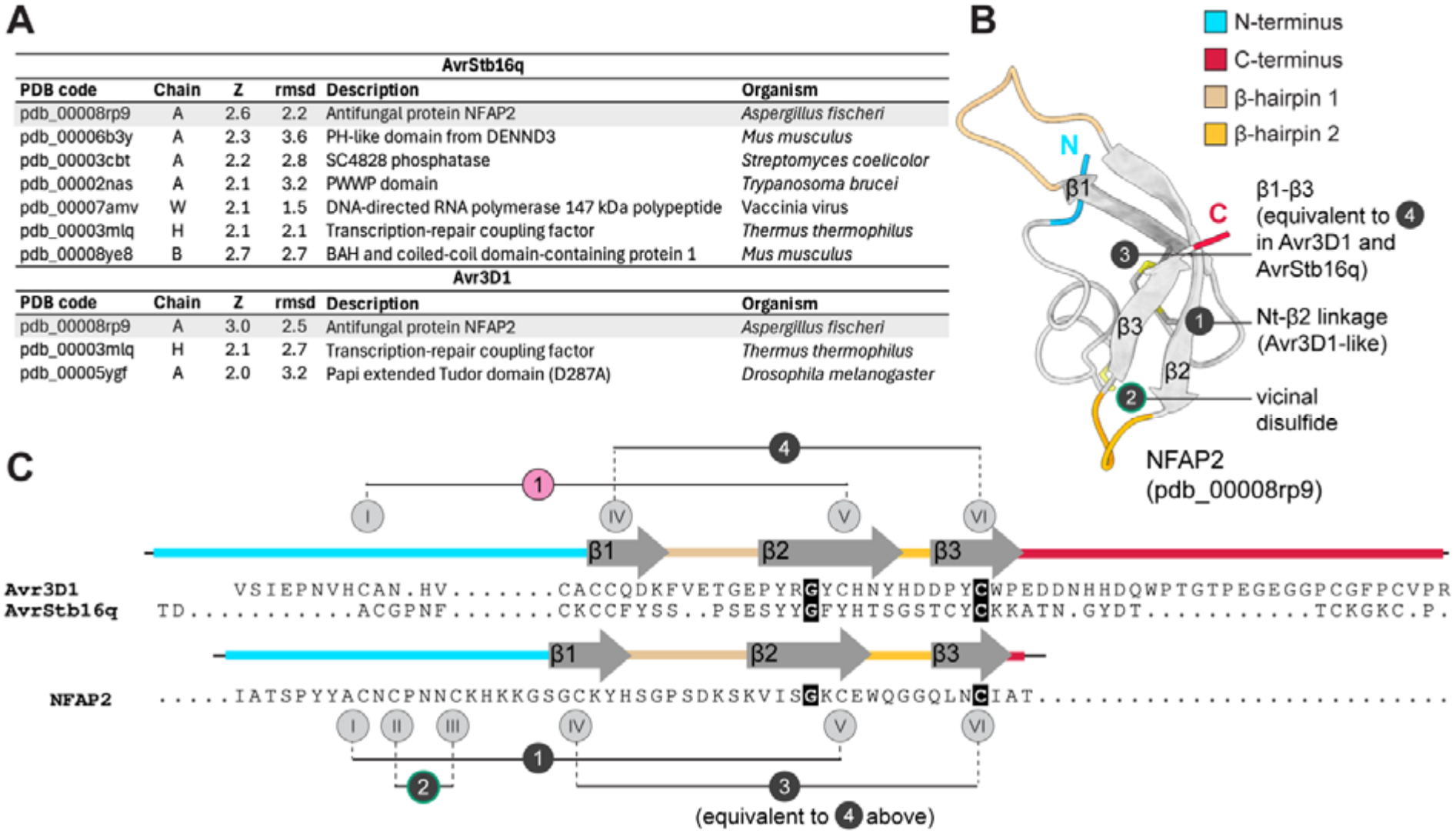
Avr3D1 and AvrStb16q are structurally related to the antifungal protein NFAP2. **(A)** DALI hits for AvrStb16q and Avr3D1 in the PDB listed with its chain, Z-score, Cα RMSD (Å), description and source organism. NFAP2 (pdb_00008rp9) was identified as the top hit. **(B)** Solution NMR structure of NFAP2 (from pdb_00008rp9), coloured to match the equivalent elements of Avr3D1 and AvrStb16q: N-terminus (cyan), C-terminus (red), β-hairpin 1 (tan) and β-hairpin 2 (gold). Disulfide bonds are shown as yellow sticks and numbered as in **(C)**. **(C)** Structure-based sequence alignment of Avr3D1, AvrStb16q and NFAP2 obtained from FoldMason visualised using ESPript. Residues conserved in all three proteins are shown in black. Secondary structure elements are drawn above the alignment for Avr3D1 and AvrStb16q and in between for NFAP2, coloured as in **(B)**. Cysteines of Avr3D1 and AvrStb16q that align with NFAP2 cysteines are numbered as in Fig 1, with their disulfides shown above the alignment. NFAP2 cysteines and disulfides are shown below. NFAP2 disulfide 1 (I–V) links the N-terminal region to β2, matching the Nt-β2 linkage of Avr3D1. NFAP2 disulfide 3 (IV–VI) corresponds to disulfide 4 of Avr3D1 and AvrStb16q. The vicinal disulfide 2 (II–III, green outline) is not conserved in the Avr3D1 or AvrStb16q structures.

Similar to Avr3D1 and AvrStb16q, NFAP2 contains three antiparallel β-strands with a central β-bulge and three disulfide bonds (Fig 2b) [29]. Notably, two of these disulfide bonds in NFAP2, namely the first (I-V) and third (IV-VI), maintain the same pattern of Cys-pairing as observed in the first and fourth disulfide bonds of the avirulence effectors, respectively (Fig 2b, c). In addition, NFAP2 disulfide 1 (I–V) links the N-terminal region to β2, matching the Nt-β2 linkage seen for Avr3D1. The second disulfide (II-III) is a vicinal bond in NFAP2 that creates an additional bridge to the N-terminus. Tóth and colleagues demonstrated that NFAP2 was able to inhibit growth of *Saccharomyces cerevisiae* and multiple species of *Candida*, utilising a yeast growth assay at protein concentrations ranging from ∼0.2-1.6 µg/mL in low cationic broth (LCM) media [32]. Given partial structural similarity and demonstrated anti-yeast activity [32], we pursued growth assays with two available yeast species, *Saccharomyces cerevisiae* and *Yarrowia lipolytica*, in the presence of purified NFAP2, Avr3D1 and AvrStb16q proteins. We found NFAP2 impairs *Y. lipolytica* growth and showed that this was media dependent, observing the effect in LCM media but not Yeast Extract Peptone Dextrose (YPD), which is a nutrient rich media (S2 Fig). NFAP2 did not impact *S. cerevisiae* in YPD, and we were unable to perform the *S. cerevisiae* inhibition assays in LCM because of general poor growth. Avr3D1 and AvrStb16q proteins showed no anti-yeast activity in the conditions tested (S2 Fig).

Further structural similarity analysis performed using both the 3Di/AA and TM-align algorithms against predicted structures from the AlphaFold Protein Structure Database [32] led to identification of a similar architecture across secreted proteins from other kingdoms of life (S3 Fig, S3 Table). These proteins all share the three β-strand topology: a curved, central β-bulge and presence of the β1-β3 disulfide linkage. Most of the hits from archaeal, bacterial and fungal species also contained the disulfide bond that links the N-terminus to the β2 strand, like the Avr3D1 structure. In some bacterial species, this fold with the two conserved disulfides has been observed to undergo tandem duplication (S3 Fig). The largest diversity of disulfide bond arrangements was found in ascomycetes with unique disulfide bond signatures linking the terminal ends of the protein to the central core along with presence of vicinal disulfide like NFAP2. None of these hits contained the exact same four-disulfide pattern seen for Avr3D1 and AvrStb16q, and it should be emphasised that these structures are predictions that require experimental validation.

Overall, our analyses demonstrate that Avr3D1 and AvrStb16q share a unique fold that appears distinct from other characterised fungal effectors, with no recognisable domain or sequence motif. A close experimentally determined relative is the antifungal protein NFAP2, which shares the three-stranded topology, the central β-bulge and two of the four disulfide bonds. However, the complete four-disulfide signature seen in these two effectors is reproduced by neither NFAP2 nor any cross-kingdom hit. For this reason, we consider these two effector structures to represent the founding members of a new structural class of fungal effectors, we designate as the ***Z****ymoseptoria tritici* **Avr-1 (ZAvr1)** fold. Notably, despite their shared core architecture, the two ZAvr1 fold effectors display contrasting surface chemistry due to differences in amino acid sequences (S4 Fig). Avr3D1 displays a strong negative charge across its entire surface (pI = 4.70) (S4a Fig). The concave surface of this protein also harbours a hydrophobic pocket, lined with several surface exposed aliphatic and aromatic residues (S4c Fig). Compared to Avr3D1, AvrStb16q displays a largely hydrophilic and an uncharged surface with discrete cationic patches (pI = 8.45) (S4b, d Fig).

### Changes at the concave face accompany the level of quantitative resistance triggered by Avr3D1 isoforms

Recognition of Avr3D1 leads to quantitative resistance via a gene-for-gene interaction in wheat cultivars carrying the resistance gene, *Stb7* [6]. Previously, across 33 isoforms of Avr3D1, 15 residues were identified to be under positive diversifying selection [6]. Meile and co-workers mapped these residues onto a predicted trRosetta model of Avr3D1, but this differs substantially from our experimental structure (12.7 Å Cα r.m.s.d., S5 Fig), requiring re-analysis. Our mapping analyses revealed that 12 of the 15 diversifying residues are surface exposed, of which 10 localise to the concave surface of Avr3D1 (Fig 3a). Notably, nine of these ten residues have either anionic or polar side chains and contribute to the negative charge in this region.

**Fig 3.**
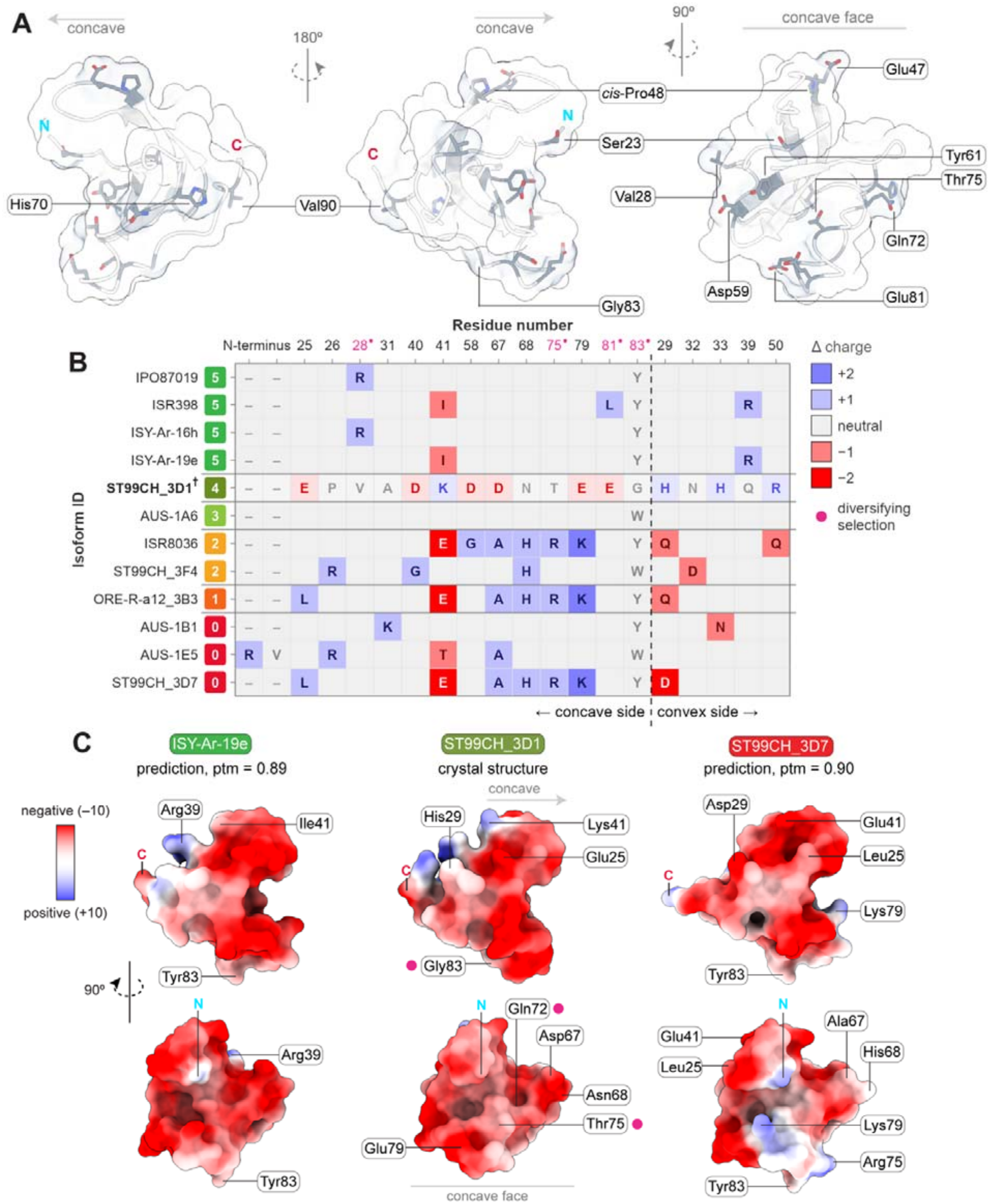
Charge-altering substitutions in less avirulent Avr3D1 isoforms concentrate on the concave face. **(A)** Crystal structure of Avr3D1 (isoform ST99CH_3D1) shown as a cartoon inside a transparent molecular surface. Arrows above the structures show the direction of the concave face. Side chains of the surface exposed 12 residues under diversifying selection [1] are shown as sticks and labelled (Ser23, Val28, Glu47, cis-Pro48, Asp59, Tyr61, His70, Gln72, Thr75, Glu81, Gly83 and Val90). **(B)** Charge-altering substitutions in the phenotyped Avr3D1 isoforms, relative to the crystallised isoform ST99CH_3D1^†^. Rows are ordered by the level of quantitative resistance triggered, from 5 (strongest) to 0 (no detectable resistance) [2]. The ST99CH_3D1 row gives the reference residue at each position, shaded by its charge (blue, positive; red, negative; grey, neutral). In the other rows, cells are labelled with the substituted residue and coloured by the change in charge (Δ charge, in units of e) as per the predicted structures for the isoforms. Columns are the 18 positions at which any isoform differs in charge from ST99CH_3D1. Position 83 (grey letters) carries no change in charge but is shown since it distinguishes AUS-1A6 from ST99CH_3D1. The two N-terminus columns show the residues inserted before Val22 in AUS-1E5. Lack of this insertion in other isoforms is marked by “–”. Positions numbered in pink (B, C) with a dot (C) are under diversifying selection [1]. Empty cells are either identical to ST99CH_3D1 or carry a substitution that does not alter charge. **(C)** Surface electrostatic potential representation of a category 5 isoform (ISY-Ar-19e; Boltz model, pTM = 0.89), the ST99CH_3D1 crystal structure (category 4) and a category 0 isoform (ST99CH_3D7; Boltz model, pTM = 0.90). The top and bottom rows are in the same orientation as the middle and right views in **(A)** respectively. Surfaces are coloured from red (negative) to blue (positive) [over −10 to +10 kcal/(mol·e)], as calculated in UCSF ChimeraX. Labels mark residues at substituted positions and are numbered according to full-length ST99CH_3D1 mature protein (residues 22–92).

Given the strong selection pressure acting on this surface, we examined changes at this region across the 12 Avr3D1 isoforms for which the level of quantitative resistance from *Stb7*-carrying wheat had been measured (assigned to categories 0 to 5, from weakest to strongest) [7]. For this, the Avr3D1 crystal structure (isoform ST99CH_3D1) was used as a template in Boltz-2 [33] to generate high-confidence models of the other 11 isoforms. We then analysed the differences between these predicted models and the experimental structure (Fig 3b). We identified every substitution that altered surface charge in the models for the 11 isoforms (categories 0–3 and 5) relative to ST99CH_3D1 crystal structure (category 4) and calculated the net charge change (Δcharge) at each position. To isolate positions with altered surface charge that discriminate between resistance levels, we removed the substituted positions with the same Δcharge in both category 5 and category 0–2 isoforms (S4 Table) and ordered them by their assigned resistance categories. We then grouped the positions by the surface on which they lie (concave or convex, Fig 3b). Histidine has a sidechain pKa close to the pH of the apoplast, which can vary during the early defence response, so its charge cannot be assigned from the model alone. All charge differences were therefore computed twice, with histidine either protonated (+1) or neutral, and showed no comparable difference (Table S5).

In ST99CH_3D1, the concave face carries six acidic residues and only one basic residue (Lys41). Substitutions in every category 0–2 isoform, that trigger weaker resistance, reverse the surface charge in this face from negative to positive (Fig 3b, Δcharge = +2, +1) through loss of acidic residues (positions 67 and 79) and gain of basic residues (positions 75, 68, 26, 31, N-terminal insertion in AUS-1E5). Of these, position 79 is not among those previously identified as under diversifying selection [7], and E79K occurs only in three closely-related isoforms (ISR8036, ORE-R-a12_3B3 and ST99CH_3D7). Compared to the concave face, changes at the convex surface shows charge reversal in the opposite direction. Here, category 0–2 isoforms either carry the same charge or gain negative charge (Δcharge = 0 to −2 across position 39), while category-5 isoforms gain a positive charge at this position (Fig 3b). Across these models, the isoforms triggering the weakest resistance were distinguished by a consistent loss of negative charge from the concave face.

Electrostatic surface depiction of the crystal structure and the predicted models display these changes clearly (Fig 3c). For example, the concave faces of ISY-Ar-19e (category 5) and ST99CH_3D1 (category 4) are uniformly negative, whereas in ST99CH_3D7 (category 0) the loss of Glu25 and Asp67 together with the substitutions N68H, T75R and E79K creates a neutral-to-positive patch across that face. It is worth noting that not every change alters charge – ST99CH_3D1 (category 4) is the only isoform with Gly83, and differs from AUS-1A6 (category 3) by the single substitution G83W, replacing glycine with a bulky aromatic residue without modifying charge. Taken together, these observations show that the reduction in the level of quantitative resistance triggered by these isoforms is accompanied by a loss of negative charge from the concave face, with changes in side-chain size in this region (e.g. G83W).

### AvrStb6 and AvrStb20q define a second effector family in *Z. tritici* – ZAvr2

Unlike the compact, single-domain structure identified for the ZAvr1 effectors, crystal structure of AvrStb6 reveals that this protein harbours a dual-domain architecture. Like AvrStb16q, AvrStb6 was produced using a baculovirus-insect cell expression system and purified to homogeneity for crystallisation (S1d Fig). At 1.41 Å, the AvrStb6 crystal structure comprised of two distinct domains at the N- and C-terminal ends, each containing two antiparallel β-strands that are linked by a β-hairpin (Fig 4a). The two domains are connected by the intervening loop 2. Each domain contains three disulfide bonds, resulting in a total of 6 disulfide bonds for this protein (Fig 4a).

**Fig 4.**
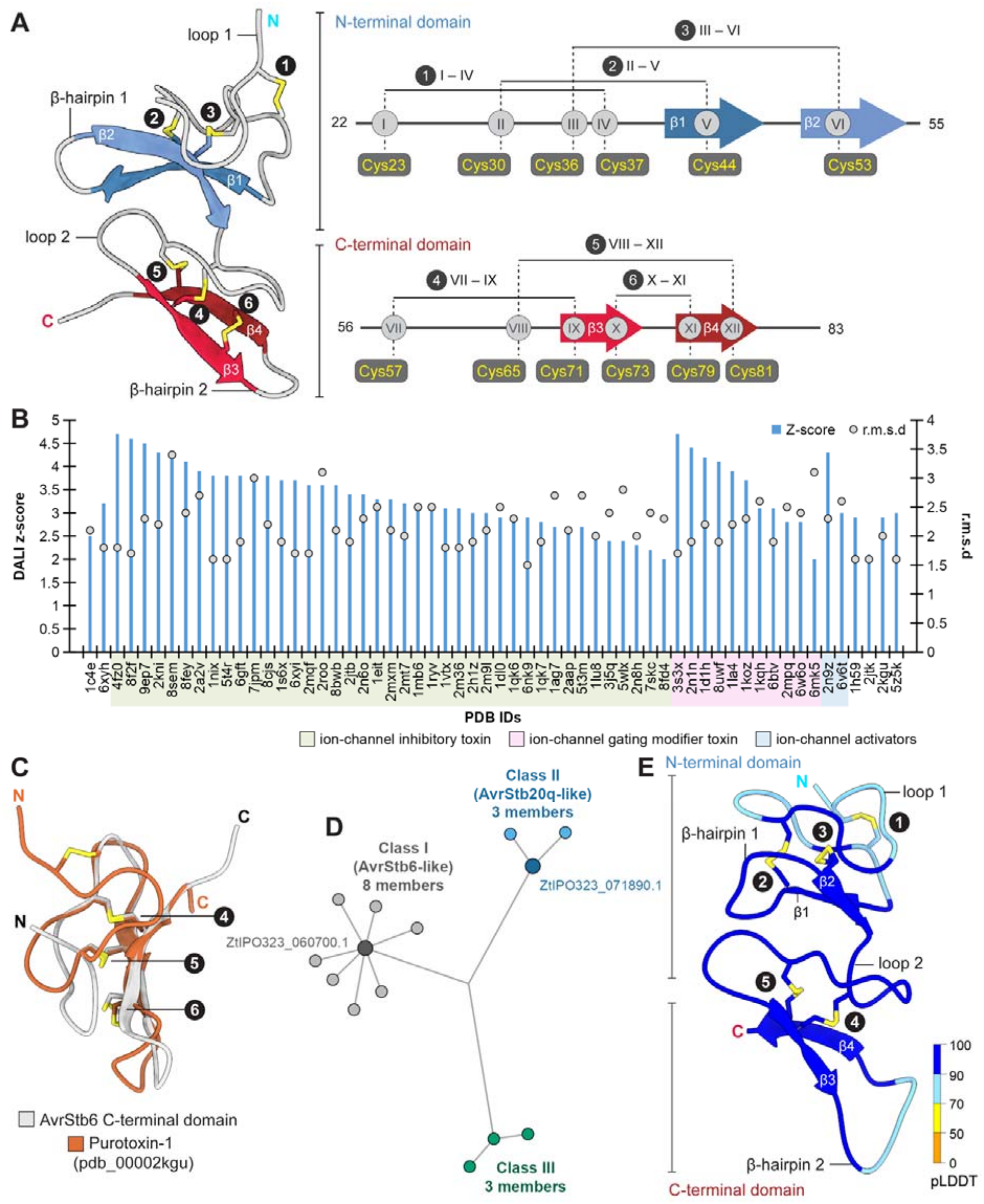
AvrStb6 is composed of dual cystine-knot domains and has several structural homologues in *Z. tritici*, including AvrStb20q. **(A)** Crystal structure of AvrStb6 (1.41 Å) and its disulfide connectivity. The N-terminal domain (residues 22–55; β1–β2, blue) and the C-terminal domain (residues 56–83; β3–β4, red) each consist of a β-hairpin held together by three disulfide bonds. The bonds are shown as yellow sticks and numbered 1–6 in the order of their appearance in the sequence, and loops are shown in grey. In the schematics on the right, cysteines are numbered I–XII in sequence order, with residue numbers from the native protein sequence. The N-terminal domain has the typical I–IV, II–V, III–VI connectivity of an inhibitor cystine knot. The C-terminal domain is linked by VII–IX, VIII–XII and X–XI. **(B)** Structural homologues of the AvrStb6 N-terminal domain in the PDB, identified with DALI server. Bars show the Z-score (left axis) and circles the Cα r.m.s.d. (Å; right axis). Hits are grouped by known function: ion-channel inhibitory toxins (green), ion-channel gating-modifier toxins (pink) and ion-channel activators (blue). Unshaded entries have unknown functions. **(C)** Superposition of the AvrStb6 C-terminal domain (grey) on the spider toxin purotoxin-1 (orange; PDB 2KGU), with AvrStb6 disulfides 4–6 labelled (0.91 Å Cα r.m.s.d). **(D)** Structural classification of AvrStb6-like proteins identified using Foldseek clustering from the predicted secretome of *Z. tritici* IPO323. Each node is a predicted effector, coloured by class, and the darker node in each class is its representative. Class I is AvrStb6-like, with 8 members including ZtIPO323_060700.1. Class II is AvrStb20q-like, with 3 members including ZtIPO323_071890.1. Class III has 3 members. **(E)** Predicted structure of AvrStb20q (pTM = 0.74), coloured by per-residue confidence (pLDDT). AvrStb20q has the same dual-domain architecture as AvrStb6 and keeps disulfides 1–5 but lacks the cysteine pair that forms disulfide 6. All secondary structure elements are labelled as in **(A)**.

Although each domain contains three disulfide bonds, they differ in their disulfide topology. The arrangement and topology of the three disulfide bonds (I-IV, II-V, III-VI) present in the N-terminal domain (Fig 4a) are identical to that found in the inhibitor cystine knot (ICK) fold [34], where the III-VI disulfide penetrates the ring formed by the other two – thereby tying a knot. Structural similarity analysis for AvrStb6 further highlights the strong resemblance to ICK proteins. Searches performed using *DALI* and *Foldseek* servers against the PDB returned cystine knot proteins that aligned exclusively to the N-terminal domain of AvrStb6 (Fig 4b, S6 Table), with majority belonging to the ω-toxin-like superfamily (SCOPe ID: 57059, S6 Table). The disulfide bonding pattern in the C-terminal domain of AvrStb6 is not a cystine knot, instead it adopts a threaded topology, closed by the VIII-XII bridge (Fig 4a). Structural similarity analyses performed with the C-terminal domain using *DALI* and *Foldseek* servers yielded no hits. However, searches with the *PDB-3D Motif* server [35] using the disulfide-bonding pattern (I-III, II-VI, IV-V) in this domain as a search motif identified the spider toxin, Purotoxin-1 [36] as a significant hit with a Cα r.m.s.d score of 0.91 Å (Fig 4c). Collectively, the hits identified for both the domains of AvrStb6 resemble toxins that are known to act on ion channels leading to either inhibition, activation or gating modification (Fig. 4b). No hits were identified for the full-length AvrStb6 protein in the context of the dual domains.

To establish whether this tandem architecture is confined to AvrStb6, we clustered predicted structures of the *Z. tritici* IPO323 secretome [37] together with the experimental structures described in this study, an analysis we detail in the following section (Fig 4d, Fig 5). Searches against the AvrStb6 crystal structure identified 14 structural homologues in a single cluster, including two sequence-homologues of AvrStb6 (Fig 4d). Interestingly, one of the members in this cluster corresponds to the effector AvrStb20q (ZtIPO323_071890.1). Indeed, the predicted structure of AvrStb20q confirms this strong structural similarity (1.3 Å Cα r.m.s.d), with all secondary structure elements conserved between the two proteins, except for the cysteine pair that forms the sixth disulfide in AvrStb6 (Fig 4e). All the members of this cluster contained the conserved N-terminal ICK motif and varied only in the C-terminal domain. Based on variations at the C-terminus, we categorised the members in this cluster into three distinct classes (Fig 4d, S6 Fig). Class-I represents the dual domain fold identified in AvrStb6 and is the dominant structural variation within this cluster, containing 8 members. Class-II represents the variation observed in AvrStb20q, with a missing disulfide bond at the C-terminus. In Class-III members, the C-terminus extends to form a third ICK motif (S6 Fig).

**Fig 5.**
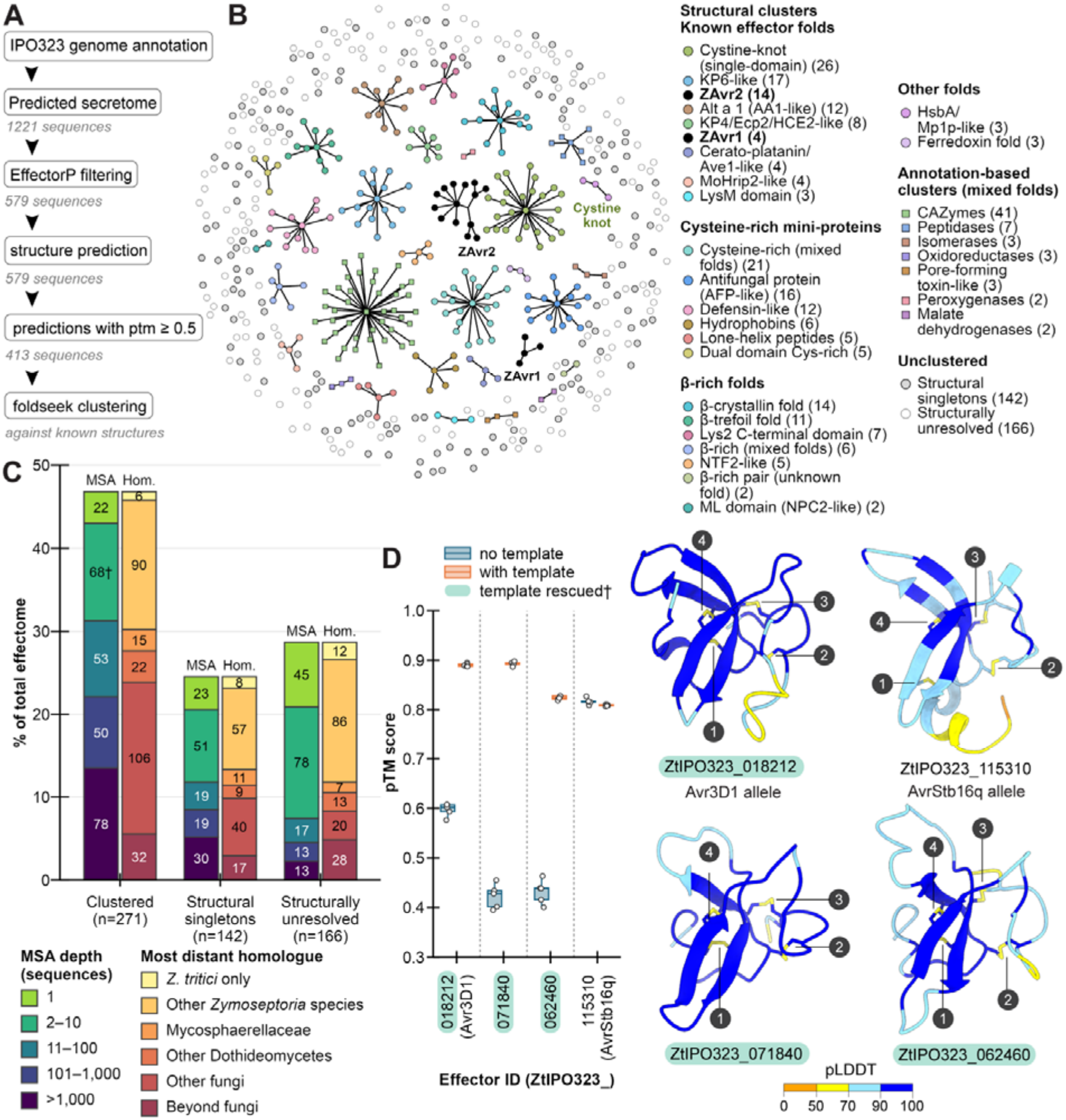
A structure-based map of the *Zymoseptoria tritici* IPO323 effectome. **(A)** Candidate effectors were taken from the secretome predicted from the IPO323 genome annotation and filtered with EffectorP (579 sequences). The mature chain of each was modelled with Boltz-2, and the 413 models with pTM ≥ 0.5 were compared to each other and with known structures using Foldseek. **(B)** Structural similarity network of all 579 effectors. Each node is one effector; the members of a cluster are linked to its hub. Circles, clusters defined by a shared fold (structural clusters), grouped as known effector folds, cysteine-rich mini-proteins, β-rich folds and other folds; squares, clusters defined by a shared functional annotation spanning several folds (functional clusters). Grey nodes, structural singletons (pTM ≥ 0.5, not clustered); white nodes, structurally unresolved effectors (pTM < 0.5). The avirulence-effector clusters ZAvr1 and ZAvr2 are shown in black; ZAvr2 is drawn as its three structural classes branching from a common point. Numbers in brackets give the number of effectors in each cluster. Node positions carry no information beyond cluster membership. **(C)** MSA depth and most distant homologue count for each structural group. Within each group, the left bar (MSA) shows the number of unique sequences in the Boltz-2 MSA of the mature chain, and the right bar (Hom.) the taxonomic level of the most distant detected homologue (from UniProtKB, BLASTp, ColabFold, UniRef100 searches and translated search of 20 fungal genomes). Bars are percentages of the 579 effectors analysed; numbers in segments are member counts. Segment containing the template-rescued ZAvr1 members in **(D)** are marked with the symbol †. **(D)** Template rescue of ZAvr1 family members. Left, pTM of five Boltz-2 predictions per effector without a template (blue) and with the Avr3D1 crystal structure as template (orange); boxes show the median and interquartile range, points individual predictions. Highlighted IDs are template rescued (†), effectors whose low template-free confidence was raised by the use of crystal structure as a template. Right, the best model of each effector coloured by pLDDT; the four disulfide bonds are numbered. ZtIPO323_115310 was modelled without a template.

The structure of AvrStb6, represents a tandem pair of toxin-like modules – an architecture that has been previously predicted for fungal effectors but not experimentally determined [38]. Cystine knots have also been identified in other fungal effectors (e.g. Avr9 from *Fulvia fulvum*) [39], however, none have been shown to exist in a dual-domain arrangement. AvrStb6 therefore represents the first experimentally determined dual-toxin-like architecture in a fungal protein, and the first for any avirulence effector. Our analyses across the *Z. tritici* secretome further suggests that several structural homologues of AvrStb6 exist in this pathogen, including AvrStb20q. Therefore, this family represents the second structural class of fungal effector unique to *Z. tritici*, which we define as ***Z****. tritici* **Avr-2 (ZAvr2)**.

### Structural landscape of the *Z. tritici* IPO323 effectome

To survey the structural diversity of the *Z. tritici* effector repertoire, we predicted the structures of all candidate effectors from the reference isolate IPO323 [37] (Fig 5a). Secreted proteins predicted from the IPO323 genome annotation were filtered with EffectorP3.0 [40], giving 579 candidate effectors, which were modelled with Boltz-2 [33]. A predicted TM-score (pTM) cut-off of 0.5 was applied to these predicted models as the threshold for a confidently predicted global fold. 413 effectors (71%) had a pTM score ≥ 0.5, whereas 166 (29%) scored less than 0.5 which we refer to as structurally unresolved. Both predicted and experimental structures were compared using *Foldseek*, and effectors sharing a fold were grouped into clusters (Fig 5b, S7 Table). Two-thirds of these effectors (271; 66%) fell into 31 clusters, 24 (210 effectors) of which are defined by a shared fold (Fig 5b). The remaining 61 effectors (out of the 271 clustered effectors) were grouped by the annotation of their best structural matches in the PDB, resulting in seven clusters spanning several folds. Model confidence was high for most clusters, with a median of 0.77 across all clustered effectors (S7a Fig).

Nine structural clusters (92 effectors) were found to adopt folds of previously characterised fungal effectors: the cystine-knot (26 members), KP6-like (17), Alt a 1-like (12), KP4/Ecp2/HCE2-like (8), cerato-platanin/Ave1-like (4), MoHrip2-like (4) and LysM (3) families, alongside the two avirulence-effector clusters identified in this study, ZAvr2 (14) and ZAvr1 (4). The remaining structural clusters comprise of small cysteine-rich proteins, including defensin-like and antifungal protein-like folds (6 clusters, 65 effectors) and β-rich folds, such as β-crystallin, β-trefoil and NTF2-like domains (7 clusters, 47 effectors). Of the 48 *Z. tritici* effector candidates characterised in earlier studies, 33 were identified in our dataset [41,42]. The five cloned avirulence effectors were distributed across three clusters: Avr3D1 and AvrStb16q in ZAvr1, AvrStb6 and AvrStb20q in ZAvr2, and AvrStb9 among the peptidases, consistent with its annotation as an S41 C-terminal processing peptidase [16]. Their placement in the network is summarised in S7 Table. The other 142 predicted effectors (pTM ≥ 0.5) did not cluster with any other effector, we refer to these as structural singletons (S7b Fig). The share of structural singletons matching a known fold was found to increase with model confidence, from 9% at pTM 0.5–0.6 to 77% at pTM 0.9–1.0 (S7b Fig), so the absence of a match in less confident models may partly reflect model quality. Only four candidates within this group matched known effector folds: a MAX-effector (AVR-Pik-like) fold, the RNase-like fold of Zt6, a NIS1-like fold and the NEP1-like protein MgNLP (S7c Fig). Among the 29 structural singletons with pTM ≥ 0.8, seven matched no known fold and are the strongest candidates for new effector folds (S7 Table).

We next sought to understand why more than a quarter (n=166) of the effectome remained structurally unresolved (pTM < 0.5). Structure prediction draws on co-evolutionary information from homologous sequences, and the depth of the multiple sequence alignment (MSA) was found to differ markedly between the clustered, structural singletons and structurally unresolved effectors (Fig 5c). 74% of structurally unresolved effectors had MSAs containing ten or fewer sequences, compared with 52% of structural singletons and 33% of clustered effectors. Half of all the effectors with a single-sequence MSA had pTM < 0.5. Structurally unresolved effectors were also more often restricted to the genus *Zymoseptoria* (59% vs 35% of clustered effectors), and their models contained a higher proportion of very-low-confidence regions (median fraction of residues with pLDDT < 50 was 0.59 vs 0.03 in clustered effectors), likely due to intrinsic disorder (S7d Fig). Absence beyond the genus was consistent with rapid sequence divergence rather than *de novo* gene birth [43], as only ∼4% of effectors lacked detectable homologues outside *Z. tritici*. Only 26 structurally unresolved effectors had deep MSAs (more than 100 sequences), and 23 of these were predicted to be largely disordered (S8 Table). Low prediction confidence was therefore associated with a lack of evolutionary information rather than a lack of defined structure, in line with the known dependence of deep-learning structure prediction on MSA depth [44].

Where co-evolutionary information is scarce, structural information supplied as a template is known to restore prediction confidence. Templates from confidently modelled members of the same protein family have been shown to raise about a third of low-confidence models to reasonable confidence [45], which can allow prediction and evaluation of models without any co-evolutionary input [46]. Within our dataset, we demonstrate this effect using the ZAvr1 family as a test case. When all 579 effector models were clustered with *Foldseek* together with the Avr3D1 and AvrStb16q crystal structures, ZtIPO323_071840 and ZtIPO323_062460 grouped with these two crystal structures along with the IPO323 alleles for Avr3D1 (ZtIPO323_018212) and for AvrStb16q (ZtIPO323_115310). However, their models fell below the confidence threshold (median pTM 0.43 and 0.44; Fig 5d). Both ZtIPO323_071840 and ZtIPO323_062460 had MSAs of only four and five sequences that were restricted to the genus *Zymoseptoria* (Fig 5c, †). Because their models appeared to adopt the ZAvr1 fold, we repeated their predictions with the Avr3D1 crystal structure as a template. This raised their pTM to 0.89 and 0.82, respectively, with little spread between replicate predictions (Fig 5d). By comparison, ZtIPO323_115310, already modelled with high confidence without a template (0.82), was unchanged (0.81). The pTM score for Avr3D1 allele, ZtIPO323_018212 rose from 0.60 to 0.89, as expected for a near-identical template. Resulting models all shared a β-rich core stabilised by four disulfide bonds (Fig 5d), confirming ZtIPO323_071840 and ZtIPO323_062460 as members of the ZAvr1 family. In this case, a single experimentally determined structure was sufficient to extend confident structural coverage to other lineage-restricted members of this family when template-free prediction could not.

## Discussion

The first avirulence effectors of *Z. tritici* were cloned almost a decade ago [6,15]. Here we describe the crystal structure of three (out of five) known Avrs. Avr3D1 and AvrStb16q share only 26% sequence identity yet adopt the common ZAvr1 fold, which based on current knowledge and tools can only be found within *Zymoseptoria* species [6]. AvrStb6 is built from two disulfide-rich domains, one of which is a cystine knot. Together with AvrStb20q and twelve other *Z. tritici* candidate effectors, AvrStb6 defines the second structural family, ZAvr2. Between them, the two ZAvr families account for four of the five avirulence effectors cloned from *Z. tritici* to date.

Identification of a new fold naturally raises the question of its function. For ZAvr1, structural similarity searches returned the anti-yeast protein NFAP2 of *Neosartorya fischeri,* as the closest relative of this fold [29]. Fungal effectors are increasingly being recognised to act against competing microbes, as well as, against their host. *Verticillium dahliae* provides the clearest examples of such cases, with VdAve1, VdAve1L and VdAMP2 manipulating host microbiota [47,48]. VdAve1L is particularly relevant here, being a highly polymorphic antimicrobial effector that escapes recognition while retaining its antimicrobial function [48]. Similar effectors have been described in *Z. tritici*. Zt6 is a ribonuclease with phytotoxic and antimicrobial activity [41], and the KP4- and KP6-like effectors inhibit fungal growth [14]. Our results indicate that neither Avr3D1 nor AvrStb16q possess anti-yeast activity under the conditions tested. The most likely explanation lies in their surfaces rather than their core structure. The antifungal activity of NFAP2 depends on electrostatic attraction to anionic membranes and is driven by a lysine-rich N-terminal segment that inserts into the bilayer [31]. Neither ZAvr1 effector carries such a segment, instead Avr3D1 is strongly anionic across its solvent-exposed surface. Nonetheless, we cannot exclude activity against the plethora of microbes not tested in this study.

A closely comparable case has been recently reported for AvrStb6 and our experimental structure adds to its proposed biological function [49]. Computational analysis of a predicted AvrStb6 model identified an amphipathic surface and returned a high-confidence antimicrobial prediction, yet the protein showed no direct growth-inhibitory activity against a panel of wheat-associated bacteria [49]. Deletion of AvrStb6 nonetheless increased sensitivity of *Z. tritici* to antagonistic wheat-associated bacteria *in vitro* across independent genetic backgrounds, for both virulent and avirulent variants. AvrStb6 was found to associate with the fungal cell wall *in vitro*, a property not shared by the other secreted *Z. tritici* effectors tested [49]. The structure of AvrStb6 was predicted as a single compact globular domain in their study, with no significant homologues identified from structural similarity searches. Our experimental structure shows that AvrStb6 is composed of two domains, with structural similarity to venom toxins that act on ion channels. The disulfide-bond network of this protein likely confers the stability required to persist on the hyphal surface and in the apoplast, while the dual-domain arrangement could offer a means for engaging two binding partners at once – for instance, a fungal cell-surface component and a bacterial target. Whether this function is shared across the wider ZAvr2 family members that differ chiefly in their C-terminal domain, remains to be tested.

The ZAvr structures also allow us to place these effectors within a repertoire that is largely built from previously described folds. Some of the largest structural clusters identified from our analysis correspond to effector folds found in many plant-associated fungi. The KP4/Ecp2/HCE2-like, KP6-like, Alt a 1-like, β-crystallin and β-trefoil folds occur in nearly all of the 20 Pezizomycotina species examined previously, [4] and are also abundant among the predicted effectors of the sister species *Z. passerinii* [50]. For KP4 and KP6, sequence orthologues are confined to *Zymoseptoria*, but the fold is found across other fungi [14]. The largest of the known-effector-fold clusters is the single-domain cystine knots (26 members), a fold established in fungal effectors and widespread among fungal secreted peptides [38,39]. What sets ZAvr2 effectors apart is therefore not the cystine knot, but its dual-domain arrangement. Together these observations support the view that fungal effectomes draw on a limited set of scaffolds that diversify at the sequence level [3,4]. Sequence homologues of most ZAvr2 members, including AvrStb20q, are present in *Z. passerinii*, but none were grouped into a structural family by Dal’Sasso *et al*, each was either a structural singleton or lacked an AlphaFold2 model [50] – suggesting that effector families may go unrecognised in purely predicted structural surveys until an experimental structure is present to anchor them. No ZAvr1 homologue was detected among the predicted *Z. passerinii* effectors, consistent with Avr3D1 homologues being confined to *Z. tritici* and its closest relatives [6].

Structure prediction is least informative for the effectors that are lineage-restricted and lack structural similarity to any known protein. More than a quarter of the *Z. tritici* effectome remained structurally unresolved. Our analyses attribute this largely to a lack of evolutionary information, and partly to their predicted disorder, rather than the absence of a defined fold. The ZAvr1 family shows how this gap can be narrowed. A single crystal structure, supplied as a template, turned two low-confidence models of lineage-restricted effectors into confident members of the family, consistent with template rescue of low-confidence models more broadly [45]. Solving one representative structure per lineage-restricted family, and template-modelling the relatives, may therefore be an efficient route to resolving the rapidly evolving part of pathogen effectomes, where Avrs are most likely to reside. These inferences, however, rest on predicted structures and clustering criteria; lineage-restricted candidates will need their gene models confirmed with expression data and their folds validated experimentally.

Template-based modelling on the Avr3D1 crystal structure also allowed us to re-interpret existing population-genetic and phenotypic data on its recognition by wheat carrying *Stb7*. Residues previously identified as under positive diversifying selection [6] concentrate on a single concave face formed by the curvature of the central β-sheet and contribute to its negative charge. Predicted structures of isoforms ordered by their level of quantitative resistance show that the negative character of this face is progressively lost, and isoforms that have lost most of this charge are the least well recognised. In addition, a single substitution (G83W) alters the dimensions of the concave face without changing its charge and shifts the avirulence phenotype. If this concave face is the functional surface of Avr3D1, isoforms must balance escape from Stb7 against loss of function – a trade-off that may explain why negative charge is lost progressively rather than abruptly, as proposed for VdAve1L [48].

Surface charge has been implicated in effector recognition before. In AvrPib from *Magnaporthe oryzae*, a discrete positively charged patch is built from five basic residues that are distributed across three separate loops [51]. Charge-neutralising and charge-reversing substitutions at these residues abolish the avirulence function of AvrPib. In AVR-Pik, mutations designed specifically to perturb charge at the receptor-effector interface were found to abolish recognition [52]. In the wheat stem-rust effector, AvrSr50, a single reciprocal charge swap was able to toggle recognition in either direction – Q121K introduced a positive charge and caused loss of recognition, while the reciprocal K121Q restored it in the virulent variant [53]. Our analysis describes a structural basis for a quantitative gene-for-gene interaction, built on identification of a surface property in Avr3D1 that varies continuously across natural isoforms and tracks a continuous range of avirulence phenotypes.

The structures reported here make it possible to study how *Z. tritici* is recognised by immune receptors in wheat. *Stb6* and *Stb16q* encode a WAK and a CRK, respectively [17,18]. With experimental structures now available for AvrStb6 and AvrStb16q, both recognition events can be examined directly. For Avr3D1, the same cannot be done as *Stb7* receptor has not been cloned, and remains a candidate locus proposed alongside *Stb12* [54,55]. Avr3D1’s shared fold with AvrStb16q may nonetheless suggest the receptor family, since sequence-divergent effectors with a common fold can be recognised by structurally related receptors. For example, the structurally related LARS effectors of *Leptosphaeria maculans* are recognised by allelic variants of a single wall-associated kinase-like locus [56–58]. The sequence-unrelated MAX effectors of *M. oryzae* are recognised by NLR pairs carrying an integrated HMA domain [52,59], and RALPH effectors of barley powdery mildew are recognised by allelic forms of the MLA receptor [60]. *Stb7* or the genes involved in Avr3D1 recognition may therefore also encode a CRK, a prediction that could help prioritise candidate genes within its mapped interval. Contrasting electrostatic surfaces of the two ZAvr1 effectors may then account for the distinct recognition specificities of *Stb7* and *Stb16q*, despite a shared scaffold. By the same reasoning, the receptor of AvrStb20q, a ZAvr2 member like AvrStb6, may belong to the WAK family, like *Stb6*.

Together, this study provides valuable insights into the three-dimensional structures of key *Z. tritici* avirulence proteins and enables us to explore how structurally similar effectors are recognised by plant cell-surface receptors. Further to this, avirulence effector structures together with genetic data, can inform on how the effector evolves to limit or escape host recognition, as we propose for Avr3D1. A greater understanding of Avr structural biology can translate into future efforts to develop synthetic resistance genes with *de novo* or re-engineered domains designed to recognise virulent Avrs that have escaped recognition by a native resistance protein.

## Materials and Methods

### Molecular cloning

For protein expression in bacteria, coding sequences corresponding to the mature Avr3D1 protein (aa 21-92) or NFAP2 protein (aa 35-86) were codon optimised for *Escherichia coli* and synthesised as gene fragments (Integrated DNA Technologies, IDT). These fragments were cloned into the pOPIN expression vector with an N-terminal 6xHis-MBP (maltose binding protein) followed by the HRV-3C protease recognition sequence [61]. For protein expression in insect cells, coding sequences corresponding AvrStb16q (aa 21-77) or AvrStb6 (aa 20-82) were codon optimised for *Spodoptera frugiperda* and synthesised as gene fragments that were cloned into the shuttle vector pOCC211 [22] with an N-terminal GP64 signal peptide followed by a 6xHis-MBP tag and a HRV-3C protease recognition sequence. All assembled constructs were verified by whole plasmid sequencing (Plasmidsaurus).

### Cell culture and transfection

Suspension culture of Sf9 cells (*Spodoptera frugiperda*, Gibco™) and HighFive™ cells (BTI-TN-5B1-4) in Insect-XPRESS™ Protein-free Insect Cell Medium (Lonza Biosciences) grown at 27°C were used in this study. Baculoviruses were generated using the FlexiBAC [22] system by co-transfecting the shuttle vectors containing genes of interest and purified, SbfI-digested DefBac bacmid into Sf9 cells via Escort™ IV transfection reagent (Sigma-Aldrich). Harvested baculoviruses were amplified in Sf9 cells prior to infection for protein expression.

### Protein expression and purification

For bacterial protein expression, plasmids containing Avr3D1 or NFAP2 were co-transformed with the CyDisCo plasmid into chemically competent SHuffle pLysY *E. coli* cells (Yu et al., 2022). Overnight cultures grown from transformants were used to inoculate large scale expression cultures in Terrific Broth (TB) media supplemented with 30 µg/mL kanamycin and 50 µg/mL gentamycin. Cultures were incubated at 30 °C with shaking at 220 rpm until OD600 reached 0.6-0.8. Following this, the flasks were cooled to 16 °C, and expression was induced with 0.2 mM isopropyl β-D-1-thiogalactopyranoside (IPTG) with shaking at 220 rpm at 16 °C. Cells were harvested after overnight expression by centrifugation (10 min, 4000 ×g, 4 °C) and frozen at – 80 °C until further use. For purification, cells were lysed by sonication (40 % amplitude, alternating 10 sec pulse-ON, 20 sec pulse-OFF) on ice. After separation of the insoluble fraction by centrifugation (25,000 ×g, 30 min, 4 °C), protein of interest was isolated from the soluble lysate using HisTrap FF column (Cytiva). The column was washed with 20 column volumes (CV) of wash buffer (50 mM HEPES pH 7.5, 300 mM NaCl, 30 mM imidazole) followed by 15 CV of elution buffer (50 mM HEPES pH 7.5, 300 mM NaCl, 300 mM imidazole). The eluted peak fractions were pooled, treated with NT* HRV-3C protease to cleave the affinity tag, then dialysed overnight at 4 °C in a buffer containing 20 mM HEPES pH 7.5, 100 mM NaCl. Following this, a reverse nickel affinity purification was performed, and the flow-through containing protein of interest was collected and concentrated for size-exclusion chromatography over a pre-equilibrated HiLoad Superdex 75pg 26/600 column with a buffer containing 20 mM HEPES pH 7.5, 100 mM NaCl (or 20 mM sodium citrate pH 6.5, 100 mM NaCl for anti-yeast assays). Peak fractions corresponding to the protein of interest were pooled then concentrated using a 3 kDa MWCO Amicon (Merck Millipore), flash frozen in liquid nitrogen, and stored at - 80 °C until further use.

For protein expression in insect cells, 20 mL of baculovirus was added per litre of HighFive™ suspension cultures (5-6 × 10^6^ cells/mL) at an MOI (multiplicity of infection) of 1 and incubated at 22 °C with shaking at 110 rpm. The medium was harvested at 72 h post infection by centrifugation and loaded onto HisTrap Excel column (Cytiva). The column was washed with 20 CV of wash buffer (20 mM sodium phosphate pH 7.5, 300-500 mM NaCl, 20 mM imidazole) followed by 15 CV of elution buffer (20 mM sodium phosphate pH 7.5, 100 mM NaCl, 500 mM imidazole). The eluted peak fractions were pooled, treated with NT* HRV-3C protease to cleave the affinity tag, then dialysed overnight at 4 °C in a buffer containing (20 mM sodium phosphate pH 7.5, 100 mM NaCl). Following this, a reverse nickel affinity purification was performed, and the flow-through containing protein of interest was collected and concentrated for size-exclusion chromatography over a pre-equilibrated HiLoad Superdex 75 or 200pg 16/600 or 26/600 column with buffer containing 20 mM sodium acetate pH 5.0, 100 mM NaCl (AvrStb6) or 20 mM sodium citrate pH 6.5, 100 mM NaCl (AvrStb16q). Peak fractions corresponding to the protein of interest were pooled, then concentrated using a 3 kDa MWCO Amicon (Merck Millipore) filter, flash frozen in liquid nitrogen, and stored at - 80 °C until further use.

### Intact Mass Spectrometry

The monoisotopic masses of all proteins purified in this study were measured on an Orbitrap Fusion Tribrid Mass Spectrometer (Thermo Fisher Scientific) coupled to Dionex Ultimate 3000 UHPLC, following liquid chromatography and heated electrospray ionisation with the results analysed using FREESTYLE software. Liquid chromatography was performed using a 15-min acetonitrile gradient on an Agilent Zorbax 300SB-C3 Rapid resolution (4.6 x 50 mm, 3.5 micron) analytical column at a flow rate of 0.5 mL/min. For all samples, purified protein at a molar concentration of 10 µM (diluted in formic acid (FA; final concentration of 0.1% [v/v])) was used. For each sample, 5–10 µL of the total sample was loaded for measurement. Theoretical monoisotopic masses were calculated using the online peptide mass calculator from Peptide Synthetics (https://www.peptidesynthetics.co.uk/tools/)

### Protein crystallization and structure determination

To find precipitating conditions that produced crystals, sparse matrix screening of Avr proteins was conducted at 18 °C using the NT8® Drop Setter Crystallization Robot (Formulatrix^®^) *via* sitting drop vapour diffusion in 96-well MRC 2 Lens crystallization plates (Swissci) containing 40 μL reservoir solutions and 400 nL sitting drops (1:1 protein: reservoir solution). For some proteins, initial crystal hits were then further optimised using hanging drop vapour diffusion grid screens where 2 μL drops (1:1 protein: reservoir solution) were suspended over 500 μL wells of reservoir solution. Protein crystallization conditions are listed in the S1 Table.

Diffraction data was collected at the Australian Synchrotron MX2 beamline and data was initially processed using the automated XDS pipeline for spot finding, indexing, and integration [62]. The diffraction data symmetry was determined in *Pointless (version 1.13.4)* and was then scaled and merged in *Aimless (version 0.8.2)* [63,64]. In *Phenix (version 1.21.2-5419)*, molecular replacement was performed using *PhaserMR (version 2.8.3)* with Alphafold3 models treated in advance with the *ProcessPredictedModel* tool [65]. Iterative cycles of model building in *Coot (version 0.9.8.96)* and refinement in *Phenix Refine* were conducted until final models were obtained [66,67]. Structure validation was performed using *MolProbity*, and the *wwPDB Validation Service* prior to deposition on the *PDBj server* [68,69]. Structure figures were generated using *UCSF Chimera (version 1.10)* [70]. Structure statistics are presented in the S2 Table.

### Structural similarity analysis with crystal structures as search models

Structure-guided multiple sequence alignment of Avr3D1, AvrStb16q and NFAP2 were generated with *FoldMason* [24], which aligns residues using the 3Di structural alphabet in combination with amino acid sequence, so that equivalence is determined by local structural environment rather than sequence similarity alone. Alignments were computed from the experimental structures of Avr3D1 and AvrStb16q with default parameters, and the reported similarity is given as the output from *FoldMason* webserver (https://search.foldseek.com/foldmason). Searches for analogous structures to the effectors were performed using the *DALI* (http://ekhidna2.biocenter.helsinki.fi/dali/) and *Foldseek* (https://search.foldseek.com/search) servers [27,28]. A probability cut-off of 0.5 was used to filter results obtained from *Foldseek* using the TM-align algorithm. Targeted searches with the effector crystal structures as query against the PDB using the 3D similarity approach was performed on the PDB server (https://www.rcsb.org/search/advanced) using a similarity score cut-off of 0.7 [35].

### Antifungal Assays

Assays were performed based on previous reports testing NFAP2 antifungal activity [71]. Single colonies of *Saccharomyces cerevisiae* or *Yarrowia lipolytica* yeasts (maintained on yeast extract glucose medium (YEGK; 0.5% [w/v] yeast extract, 1% [w/v] D-glucose; 1% [w/v] KH_2_PO_4_, 2% [w/v] agar) at 4 °C) were inoculated into 10 mL of Yeast Extract Peptone Dextrose (YPD) media (1% [w/v] yeast extract, 2% [w/v] peptone, 2% [w/v] D-glucose) supplemented with 100 ng/mL ampicillin, then incubated shaking at 30 °C 220 rpm for 24 h. Fresh YPD media or low cationic broth media (LCM; 0.025% [w/v] yeast extract, 0.0125% [w/v] peptone, 0.5% [w/v] D-glucose) was inoculated with the overnight culture and grown shaking at 30 °C 220 rpm until the yeasts reached mid-log phase. Yeast cells were washed three times with LCM prior to growth to mid-log phase in LCM. *S. cerevisiae* did not grow in LCM and was therefore not included in the assay. In the wells of flat-bottom 96-well microtiter plates, 100 μL of AvrStb16q, Avr3D1, or NFAP2 protein was assayed at two-fold dilutions (100 – 1.563 µg/mL) with 100 μL of yeast cells at 1 × 10^5^ cells/mL. Cells and protein were diluted with YPD or LCM media. Fresh media (YPD or LCM) was used for background subtraction, and untreated control wells containing 100 µL of 1 × 10^5^ cells/mL + 100 µL of media (YPD or LCM) were considered 100% growth. The microtiter plates were incubated stationary at 30 °C for 24 h. Wells were briefly resuspended with manual pipetting and absorbance (OD_600_) measurements at the centre of each well were taken using an Infinite 200Pro plate reader (Tecan) with 10s of shaking followed by 5s wait time, for every half-plate measurement. Three technical and two biological replicates were performed, and data was plotted in R (version 4.4.2) using ggplot2.

### Charge-substitution heatmap of Avr3D1 isoforms

Mature Avr3D1 sequences of the 11 phenotyped isoforms were obtained from Meile and co-workers [7] and residues were numbered in reference to the full-length ST99CH_3D1 sequence (aa 22-92), which aligns with the numbering of the crystal structure. Avirulence categories (from 0, virulent to 5, most avirulent) were also taken from [7]. Positions under diversifying selection were obtained from [6].

Structural models of the 11 non-reference isoforms were generated with Boltz-2 [33] using the Avr3D1 crystal structure (chain A) as template, and for each isoform the model with the highest pTM of 10 samples was retained. The experimental Avr3D1 (isoform ST99CH_3D1) structure was used as a template for prediction. Models were aligned to the reference by sequence rather than by residue number, since AUS-1E5 contained N-terminal insertions. Each residue was assigned a formal side-chain charge of −1 (Asp, Glu), +1 (Lys, Arg, His) or 0 (all others). Histidine was treated as protonated, as expected in the acidic apoplast; the effect of treating it as neutral is reported in S5 Table. N-terminal amino and C-terminal carboxyl groups were not considered. For each isoform and position the change in charge relative to the reference was calculated as Δq = q(isoform) − q(ST99CH_3D1). Every position at which at least one of the 11 isoforms carries a charge-altering substitution was considered (22 positions, 28 distinct substitutions; S4 Table). Positions at which the same change in charge occurs in both the category-5 and the category 0–2 isoforms were excluded as uninformative about the avirulence spectrum (positions 23, 57, 59, 70 and 72). Displayed positions were assigned to the concave or convex face of Avr3D1 by visual inspection of the molecular surface of the crystal structure in UCSF ChimeraX (version 1.10), and solvent exposure was assessed from the solvent-accessible surface area of each residue. Heatmaps were drawn in R (version 4.5.2).

### Structural clustering of *Z. tritici* effectome

To define a list of candidate Z. tritici effectors for structural homologue searches, we used gene models from the recently updated IPO323 genome annotation, downloaded from https://bioinfo.bioger.inrae.fr/portal/data-browser/public/zymoseptoria/genomes/tritici/IPO323 [37]. Gene models were filtered to include those encoding proteins with a signal peptide predicted by SignalP4.1 (n = 1386), while proteins predicted to encode transmembrane domains by DeepTMHMM (v1.0) were removed [72,73]. The secretome (n = 1221) was filtered for candidate effectors using EffectorP3.0, with proteins predicted as cytoplasmic or apoplastic effectors (EffectorP score > 0.5) retained for further analysis (n = 578) [40]. Avr3D1 was absent from the IPO323 gene annotation and was annotated manually on chromosome NC_018212.1 giving a total of 579 candidate effectors for further analysis. For AvrStb9 (ZtIPO323_007790.1), full-length gene model (GenBank OP376567, mature residues 19-727) in place of the truncated IPO323 gene model was used.

Structures were predicted for the 579 candidate effectors defined above using Boltz-2 [33] with MSAs generated through the ColabFold MSA server [74]. Predictions were run in batches, with default settings unless otherwise specified (recycling steps = 2, diffusion samples = 3 and potentials enabled). MSA depth was taken as the number of unique sequences in the Boltz-2 MSA of each effector. For each effector, the model with the highest pTM across all runs was retained. The final set contained 549 models of the mature chain with the signal peptide removed and 28 full-length models for which presence of signal peptide improved model confidence. pTM, mean pLDDT, sequence type and checksum for every model are given in S7 Table. For the ZAvr1 members modelled on the crystal structure the templated pTM was used; for all other effectors the template-free pTM was used.

All 578 models were compared to each other in an all-versus-all structural comparison by TM-align as implemented in tmtools [75], giving 166,753 pairs. For each pair the TM-score was normalised by chain in turn and the smaller of the two values was taken, so that a small protein matching a part of a larger one could be accounted for. The 413 models with pTM ≥ 0.5 were searched with Foldseek [27] against the PDB, AFDB/Swiss-Prot and AFDB/Proteome databases. Hits were retained at a TM-score of ≥ 0.5, and the top hit per effector per database, together with its description and putative functional category, was used for annotation. Candidate effectors were grouped into clusters based on two criteria. Structural clusters were defined by a shared fold, either by mutual TM-score (≥ 0.5) or by similarity to a reference structure; annotation-based clusters were defined by a shared functional annotation of the best structural match and they span several folds. Clusters were seeded from the Foldseek annotation of each effector. For the ZAvr1 and ZAvr2 clusters anchored to an experimental reference structure, membership was defined by similarity to that reference (TM-score ≥ 0.5) rather than by all-versus-all TM-score. Pooled annotation labels that contained more than one-fold were split, and splits were supported by independent evidence where available, including Pfam domain scans, disulfide connectivity and cysteine count. Every assignment, the criterion used and the supporting evidence are listed in S7 Table. Internal cohesion of each cluster, reported as the median and interquartile range of pairwise TM-scores between members, is given in S7 Table and Fig. S7. The network was drawn in R (version 4.5.2) using igraph and ggraph [76]. Each cluster is shown as a star with its members linked to the representative, the member with the highest database TM-score. Node positions carry no information beyond cluster membership.

## Author Contributions

Conceptualization: Simon J. Williams, Nuren Tasneem, Emily M. Cross

Data curation: Nuren Tasneem, Emily M. Cross, Erin H. Hill

Funding acquisition: Simon J. Williams, Peter S. Solomon, Andrew Milgate

Investigation: Nuren Tasneem, Emily M. Cross

Methodology: Nuren Tasneem, Emily M. Cross, Erin H. Hill

Project administration: Simon J. Williams, Peter S. Solomon, Andrew Milgate

Resources: Simon J. Williams, Peter S. Solomon, Cyrille Saintenac, Andrea Sanchez-Vallet, Anne Genissel, Marc-Henri Lebrun

Supervision: Simon J. Williams, Peter S. Solomon

Validation: Simon J. Williams, Peter S. Solomon

Visualisation: Nuren Tasneem

Writing – original draft: Nuren Tasneem, Emily M. Cross, Simon J. Williams, Erin H. Hill

Writing – review & editing: Nuren Tasneem, Emily M. Cross, Erin H. Hill, Anne Genissel, Marc-Henri Lebrun, Cyrille Saintenac, Andrea Sanchez-Vallet, Andrew Milgate, Peter S. Solomon, Simon J. Williams

## Acknowledgements

This research was undertaken in part using the MX2 beamline at the Australian Synchrotron, part of ANSTO, and made use of the Australian Cancer Research Foundation (ACRF) detector. N.T. acknowledges support from the Australian Institute of Nuclear Science and Engineering (AINSE) for the Postgraduate Research Award (ALNSTU25121). E.M.C acknowledges support from the AINSE Early Career Research Grant (ALNGRA2503). S.J.W. was supported by ARC Future fellowships (FT200100135). The work was conducted as a co-investment between ANU and the Grain Research Development Corporation under project ANU2307-001RTX.

## Data availability

Atomic coordinates and structure factors for Avr3D1, AvrStb16q and AvrStb6 have been deposited in the Protein Data Bank Japan (PDBj) under the accession codes: pdb_000047XS, pdb_000047YH, and pdb_000048GS. All predicted structural models generated in this study along with analysis code used to generate the results in Fig 3b and Fig 5b, 5c are available at Zenodo (https://doi.org/10.5281/zenodo.24732657), released under CC BY 4.0. Any other relevant information can be obtained from the corresponding authors upon request.

## Declaration

Claude Code (Anthropic) was used to assist in troubleshooting the R scripts that generated Fig 3b and Fig 5b-c. All outputs were checked against the underlying data, and the scripts are archived with the data at Zenodo (DOI: 10.5281/zenodo.24732657).

## Supporting Information captions

### Supporting Figures

S1 Fig. Purification and intact mass analysis of recombinant (A) AvrStb16q, (B) Avr3D1, (C) NFAP2 and (D) AvrStb6.

S2 Fig. Yeast growth assays in the presence of Avr3D1, AvrStb16q or NFAP2.

S3 Fig. Foldseek hits against AFDB identify predicted structures with components of the ZAvr1 fold that are found in bacteria, archaea and eukaryotes.

S4 Fig. Avr3D1 and AvrStb16q differ in surface charge and hydrophobicity despite sharing a fold.

S5 Fig. The predicted Avr3D1 model used in earlier work differs substantially from the crystal structure.

S6 Fig. Representative predicted structures of the three classes of ZAvr2-like proteins in Z. tritici IPO323.

S7 Fig. Structural classification of the predicted *Z. tritici* IPO323 effectome.

### Supporting Tables

S1 Table. Crystallisation conditions for each effector.

S2 Table. Data collection and refinement statistics.

S3 Table. Structural homologues of Avr3D1 and AvrStb16q in the AlphaFold Database.

S4 Table. Charge-changing substitutions among Avr3D1 isoforms.

S5 Table. Net charge change per Avr3D1 isoform, by face and histidine protonation state.

S6 Table. DALI structural hits for AvrStb6.

S7 Table. Structural clustering of the *Zymoseptoria tritici* IPO323 predicted effectome.

S8 Table. Structurally unresolved effectors with deep multiple sequence alignments (MSA).

## References

1. Lo Presti L, Lanver D, Schweizer G, Tanaka S, Liang L, Tollot M. Fungal effectors and plant susceptibility. Annual Review of Plant Biology. 2015;66: 513–545. doi:10.1146/annurev-arplant-043014-114623

2. Le Naour-Vernet M, Lahfa M, Maidment J, Padilla A, Roumestand C, de Guillen K. Structure-guided insights into the biology of fungal effectors. New Phytologist. 2025;246: 1460–1477.

3. Seong K, Krasileva KV. Prediction of effector protein structures from fungal phytopathogens enables evolutionary analyses. Nat Microbiol. 2023;8: 174–187. doi:10.1038/s41564-022-01287-6

4. Derbyshire MC, Raffaele S. Surface frustration re-patterning underlies the structural landscape and evolvability of fungal orphan candidate effectors. Nat Commun. 2023;14: 5244. doi:10.1038/s41467-023-40949-9

5. Brown JKM, Chartrain L, Lasserre-Zuber P, Saintenac C. Genetics of resistance to *Zymoseptoria tritici* and applications to wheat breeding. Fungal Genetics and Biology. 2015;79: 33–41. doi:10.1016/j.fgb.2015.04.017

6. Meile L, Croll D, Brunner PC, Plissonneau C, Hartmann FE, McDonald BA, et al. A fungal avirulence factor encoded in a highly plastic genomic region triggers partial resistance to septoria tritici blotch. New Phytologist. 2018;219: 1048–1061. doi:10.1111/nph.15180

7. Meile L, Garrido-Arandia M, Bernasconi Z, Peter J, Schneller A, Bernasconi A, et al. Natural variation in Avr3D1 from Zymoseptoria sp. contributes to quantitative gene-for-gene resistance and to host specificity. 2023;238: 1562–1577. doi:10.1111/nph.18690

8. Langlands-Perry C, Pitarch A, Lapalu N, Cuenin M, Bergez C, Noly A, et al. Quantitative and qualitative plant-pathogen interactions call upon similar pathogenicity genes with a spectrum of effects. Front Plant Sci. 2023;14. doi:10.3389/fpls.2023.1128546

9. Kildea S, Byrne J j, Cucak M, Hutton F. First report of virulence to the septoria tritici blotch resistance gene Stb16q in the Irish Zymoseptoria tritici population. New Disease Reports. 2020;41: 13–13. doi:10.5197/j.2044-0588.2020.041.013

10. Kildea S, Sheppard L, Cucak M, Hutton F. Detection of virulence to septoria tritici blotch (STB) resistance conferred by the winter wheat cultivar Cougar in the Irish Zymoseptoria tritici population and potential implications for STB control. Plant Pathology. 2021;70: 2137–2147. doi:10.1111/ppa.13432

11. Meile L, Carrasco-López C, Lorrain C, Kema GHJ, Saintenac C, Sanchez-Vallet A. The molecular dialogue between *Zymoseptoria tritici* and wheat. MPMI. 2024; MPMI-08-24-0091-IRW. doi:10.1094/MPMI-08-24-0091-IRW

12. Marshall R, Kombrink A, Motteram J, Loza-Reyes E, Lucas J, Hammond-Kosack KE, et al. Analysis of Two in Planta Expressed LysM Effector Homologs from the Fungus Mycosphaerella graminicola Reveals Novel Functional Properties and Varying Contributions to Virulence on Wheat. Plant Physiol. 2011;156: 756–769. doi:10.1104/pp.111.176347

13. Tian H, MacKenzie CI, Rodriguez-Moreno L, van den Berg GCM, Chen H, Rudd JJ, et al. Three LysM effectors of Zymoseptoria tritici collectively disarm chitin-triggered plant immunity. Molecular Plant Pathology. 2021;22: 683–693. doi:10.1111/mpp.13055

14. de Guillen K, Mammri L, Gracy J, Padilla A, Barthe P, Hoh F, et al. Zymoseptoria tritici Effectors Structurally Related to Killer Proteins UmV-KP4 and UmV-KP6 Inhibit Fungal Growth, and Define Extended Protein Families in Fungi. Molecular Plant Pathology. 2025;26: e70141. doi:10.1111/mpp.70141

15. Zhong Z, Marcel TC, Hartmann FE, Ma X, Plissonneau C, Zala M, et al. A small secreted protein in Zymoseptoria tritici is responsible for avirulence on wheat cultivars carrying the Stb6 resistance gene. New Phytologist. 2017;214: 619–631. doi:10.1111/nph.14434

16. Reda Amezrou, Colette Audéon, Jérôme Compain, Sandrine Gélisse, Aurélie Ducasse, Cyrille Saintenac, et al. A secreted protease-like protein in Zymoseptoria tritici is responsible for avirulence on Stb9 resistance gene in wheat. 2023;19: e1011376–e1011376. doi:10.1371/journal.ppat.1011376

17. Cyrille Saintenac, Saintenac C, Wing-Sham Lee, Lee W-S, Florence Cambon, Cambon F, et al. Wheat receptor-kinase-like protein Stb6 controls gene-for-gene resistance to fungal pathogen Zymoseptoria tritici. Nature Genetics. 2018;50: 368–374. doi:10.1038/s41588-018-0051-x

18. Cyrille Saintenac, Saintenac C, Cyrille Saintenac, Florence Cambon, Florence Cambon, Florence Cambon, et al. A wheat cysteine-rich receptor-like kinase confers broad-spectrum resistance against Septoria tritici blotch. Nature Communications. 2021;12: 433–433. doi:10.1038/s41467-020-20685-0

19. Hafeez AN, Chartrain L, Feng C, Cambon F, Clarke M, Griffiths S, et al. Septoria tritici blotch resistance gene Stb15 encodes a lectin receptor-like kinase. Nat Plants. 2025;11: 410–420. doi:10.1038/s41477-025-01920-2

20. Camille M, Pitarch A, Madison V-K, Ulysse G, Prieur SL, Dupont L, et al. Unravelling molecular mechanisms involved in overcoming Stb16q wheat resistance to Zymoseptoria tritici : map based cloning of AVR-Stb16q. 2024. Available: https://hal.science/hal-05661100

21. Yu DS, Outram MA, Crean E, Smith A, Sung Y-C, Darma R, et al. Optimized Production of Disulfide-Bonded Fungal Effectors in Escherichia coli Using CyDisCo and FunCyDisCo Coexpression Approaches. Mol Plant Microbe Interact. 2022;35: 109–118. doi:10.1094/MPMI-08-21-0218-TA

22. Lemaitre RP, Bogdanova A, Borgonovo B, Woodruff JB, Drechsel DN. FlexiBAC: a versatile, open-source baculovirus vector system for protein expression, secretion, and proteolytic processing. BMC Biotechnology. 2019;19: 20. doi:10.1186/s12896-019-0512-z

23. Abramson J, Adler J, Dunger J, Evans R, Green T, Pritzel A, et al. Accurate structure prediction of biomolecular interactions with AlphaFold 3. Nature. 2024;630: 493–500. doi:10.1038/s41586-024-07487-w

24. Gilchrist CLM, Mirdita M, Steinegger M. Multiple Protein Structure Alignment at Scale with FoldMason. bioRxiv; 2024. p. 2024.08.01.606130. doi:10.1101/2024.08.01.606130

25. Franceschetti M, Maqbool A, Jiménez-Dalmaroni MJ, Pennington HG, Kamoun S, Banfield MJ. Effectors of Filamentous Plant Pathogens: Commonalities amid Diversity. Microbiol Mol Biol Rev. 2017;81: e00066–16. doi:10.1128/MMBR.00066-16

26. Blum M, Andreeva A, Florentino LC, Chuguransky SR, Grego T, Hobbs E, et al. InterPro: the protein sequence classification resource in 2025. Nucleic Acids Res. 2025;53: D444–D456. doi:10.1093/nar/gkae1082

27. van Kempen M, Kim S, Tumescheit C, Mirdita M, Lee J, Gilchrist C. Fast and accurate protein structure search with Foldseek. Nature Biotechnology. 2024;42: 243–246. doi:10.1038/s41587-023-01773-0

28. Holm L. Dali server: structural unification of protein families. Nucleic Acids Res. 2022;50: W210–W215. doi:10.1093/nar/gkac387

29. Czajlik A, Holzknecht J, Galgóczy L, Tóth L, Poór P, Ördög A, et al. Solution Structure, Dynamics, and New Antifungal Aspects of the Cysteine-Rich Miniprotein PAFC. Int J Mol Sci. 2021;22: 1183. doi:10.3390/ijms22031183

30. Toth AM, Kuo C-W, Khoo K-H, Jarvis DL. A new insect cell glycoengineering approach provides baculovirus-inducible glycogene expression and increases human-type glycosylation efficiency. Journal of Biotechnology. 2014;182–183: 19–29. doi:10.1016/j.jbiotec.2014.04.011

31. Toth L, Varadi G, Borics A, Batta G, Kele Z, Vendrinszky A, et al. Anti-candidal activity and functional mapping of recombinant and synthetic Neosartorya fischeri antifungal protein 2 (NFAP2). Frontiers in Microbiology. 2018;9: 393. doi:10.3389/fmicb.2018.00393

32. Varadi M, Anyango S, Deshpande M, Nair S, Natassia C, Yordanova G, et al. AlphaFold Protein Structure Database: massively expanding the structural coverage of protein-sequence space with high-accuracy models. Nucleic Acids Res. 2022;50: D439–D444. doi:10.1093/nar/gkab1061

33. Passaro S, Corso G, Wohlwend J, Reveiz M, Thaler S, Somnath VR, et al. Boltz-2: Towards Accurate and Efficient Binding Affinity Prediction. bioRxiv; 2025. p. 2025.06.14.659707. doi:10.1101/2025.06.14.659707

34. Pallaghy PK, Norton RS, Nielsen KJ, Craik DJ. A common structural motif incorporating a cystine knot and a triple-stranded β-sheet in toxic and inhibitory polypeptides. Protein Science. 1994;3: 1833–1839. doi:10.1002/pro.5560031022

35. Segura J, Sanchez-Garcia R, Bittrich S, Rose Y, Burley SK, Duarte JM. Multi-scale structural similarity embedding search across entire proteomes. Bioinformatics. 2026;42: btag058. doi:10.1093/bioinformatics/btag058

36. Grishin EV, Savchenko GA, Vassilevski AA, Korolkova YV, Boychuk YA, Viatchenko-Karpinski VY, et al. Novel peptide from spider venom inhibits P2X3 receptors and inflammatory pain. Annals of Neurology. 2010;67: 680–683. doi:10.1002/ana.21949

37. Lapalu N, Lamothe L, Petit Y, Genissel A, Delude C, Feurtey A, et al. Improved Gene Annotation of the Fungal Wheat Pathogen Zymoseptoria tritici Based on Combined Iso-Seq and RNA-Seq Evidence. Molecular Plant-Microbe Interactions. 2025;38: 834–847. doi:10.1094/MPMI-07-25-0077-TA

38. Zhao J, Yuan S, Gao B, Zhu S. Molecular diversity of fungal inhibitor cystine knot peptides evolved by domain repeat and fusion. FEMS Microbiology Letters. 2018;365: fny158. doi:10.1093/femsle/fny158

39. Vervoort J, van den Hooven HW, Berg A, Vossen P, Vogelsang R, Joosten MHAJ, et al. The race-specific elicitor AVR9 of the tomato pathogen Cladosporium fulvum: a cystine knot protein. FEBS Letters. 1997;404: 153–158. doi:10.1016/S0014-5793(97)00117-8

40. Sperschneider J, Dodds PN. EffectorP 3.0: prediction of apoplastic and cytoplasmic effectors in fungi and oomycetes. Molecular Plant-Microbe Interactions. 2022;35: 145–156. doi:10.1094/MPMI-08-21-0201-R

41. Kettles GJ, Bayon C, Canning G, Rudd JJ, Kanyuka K. Apoplastic recognition of multiple candidate effectors from the wheat pathogen Zymoseptoria tritici in the nonhost plant Nicotiana benthamiana. New Phytologist. 2017;213: 338–350. doi:10.1111/nph.14215

42. Thynne E, Ali H, Seong K, Abukhalaf M, Guerreiro MA, Flores-Nunez VM, et al. An array of Zymoseptoria tritici effectors suppress plant immune responses. Molecular Plant Pathology. 2024;25: e13500. doi:10.1111/mpp.13500

43. Weisman CM, Murray AW, Eddy SR. Many, but not all, lineage-specific genes can be explained by homology detection failure. PLOS Biology. 2020;18: e3000862. doi:10.1371/journal.pbio.3000862

44. Jumper J, Evans R, Pritzel A, Green T, Figurnov M, Ronneberger O, et al. Highly accurate protein structure prediction with AlphaFold. Nature. 2021;596: 583–589. doi:10.1038/s41586-021-03819-2

45. Costa F, Blum M, Bateman A. Keeping it in the family: using protein family templates to rescue low confidence AlphaFold2 models. Bioinformatics Advances. 2024;4: vbae188. doi:10.1093/bioadv/vbae188

46. Roney JP, Ovchinnikov S. State-of-the-art estimation of protein model accuracy using AlphaFold. Physical Review Letters. 2022;129: 238101. doi:10.1103/PhysRevLett.129.238101

47. Snelders NC, Rovenich H, Petti GC, Rocafort M, van den Berg GCM, Vorholt JA, et al. Microbiome manipulation by a soil-borne fungal plant pathogen using effector proteins. Nat Plants. 2020;6: 1365–1374. doi:10.1038/s41477-020-00799-5

48. Snelders NC, Boshoven JC, Song Y, Schmitz N, Fiorin GL, Rovenich H, et al. A highly polymorphic effector protein promotes fungal virulence through suppression of plant-associated Actinobacteria. New Phytologist. 2023;237: 944–958. doi:10.1111/nph.18576

49. Florez L, Flores-Nuñez V, Francisco C, Berndt H, Leippe M, Cassidy L, et al. An effector protein that protects a fungal pathogen from the plant microbiota during host colonisation. bioRxiv; 2026. p. 2026.06.10.731356. doi:10.64898/2026.06.10.731356

50. Dal’Sasso TCS, Stukenbrock EH. Conserved protein folds underpin the diversification of secreted proteins in a fungal pathogen. BMC Microbiol. 2026;26: 768. doi:10.1186/s12866-026-05518-2

51. Zhang X, He D, Zhao Y, Cheng X, Zhao W, Taylor IA, et al. A positive-charged patch and stabilized hydrophobic core are essential for avirulence function of AvrPib in the rice blast fungus. The Plant Journal. 2018;96: 133–146. doi:10.1111/tpj.14023

52. Maqbool A, Saitoh H, Franceschetti M, Stevenson CEM, Uemura A, Kanzaki H, et al. Structural basis of pathogen recognition by an integrated HMA domain in a plant NLR immune receptor. eLife. 2015;4: e08709. doi:10.7554/eLife.08709

53. Ortiz D, Chen J, Outram MA, Saur IML, Upadhyaya NM, Mago R, et al. The stem rust effector protein AvrSr50 escapes Sr50 recognition by a substitution in a single surface-exposed residue. New Phytologist. 2022;234: 592–606. doi:10.1111/nph.18011

54. Chartrain L, Berry ST, Brown JKM. Resistance of wheat line kavkaz-k4500 L.6.a.4 to septoria tritici blotch controlled by isolate-specific resistance genes. Phytopathology. 2005;95: 664–671. doi:10.1094/PHYTO-95-0664

55. Mccartney CA, Brûlé-babel AL, Lamari L, Somers DJ. Chromosomal location of a race-specific resistance gene to Mycosphaerella graminicola in the spring wheat ST6. Theoretical and Applied Genetics. 2003;107: 1181–6. doi:10.1007/s00122-003-1359-0

56. Lazar N, Mesarich CH, Petit-Houdenot Y, Talbi N, de la Sierra-Gallay IL, Zélie E, et al. A new family of structurally conserved fungal effectors displays epistatic interactions with plant resistance proteins. PLOS Pathogens. 2022;18: e1010664. doi:10.1371/journal.ppat.1010664

57. Larkan NJ, Ma L, Haddadi P, Buchwaldt M, Parkin IAP, Djavaheri M, et al. The Brassica napus wall-associated kinase-like (WAKL) gene Rlm9 provides race-specific blackleg resistance. Plant J. 2020;104: 892–900. doi:10.1111/tpj.14966

58. Haddadi P, Larkan NJ, Van deWouw A, Zhang Y, Xiang Neik T, Beynon E, et al. Brassica napus genes Rlm4 and Rlm7, conferring resistance to Leptosphaeria maculans, are alleles of the Rlm9 wall-associated kinase-like resistance locus. Plant Biotechnol J. 2022;20: 1229–1231. doi:10.1111/pbi.13818

59. Cesari S, Thilliez G, Ribot C, Chalvon V, Michel C, Jauneau A, et al. The rice resistance protein pair RGA4/RGA5 recognizes the Magnaporthe oryzae effectors AVR-Pia and AVR1-CO39 by direct binding. The Plant Cell. 2013;25: 1463–1481. doi:10.1105/tpc.112.107201

60. Bauer S, Yu D, Lawson AW, Saur IML, Frantzeskakis L, Kracher B, et al. The leucine-rich repeats in allelic barley MLA immune receptors define specificity towards sequence-unrelated powdery mildew avirulence effectors with a predicted common RNase-like fold. PLOS Pathogens. 2021;17: e1009223. doi:10.1371/journal.ppat.1009223

61. Bentham A, Youles M, Mendel M, Varden F, Concepcion Jcd, Banfield M. pOPIN-GG: A resource for modular assembly in protein expression vectors. bioRxiv. 2021; 2021.08.10.455798. doi:10.1101/2021.08.10.455798

62. Aragao D, Aishima J, Cherukuvada H, Clarken R, Clift M, Cowieson N. MX2: a high-flux undulator microfocus beamline serving both the chemical and macromolecular crystallography communities at the Australian Synchrotron. Journal of Synchrotron Radiation. 2018;25: 885–891. doi:10.1107/S1600577518003120

63. Evans P, Murshudov G. How good are my data and what is the resolution? Acta Crystallographica Section D Biological Crystallography. 2013;69: 1204–1214. doi:10.1107/S0907444913000061

64. Evans P. Scaling and assessment of data quality. Acta Crystallographica Section D Biological Crystallography. 2006;62: 72–82. doi:10.1107/S0907444905036693

65. Liebschner D, Afonine P, Baker M, Bunkoczi G, Chen V, Croll T. Macromolecular structure determination using X-rays, neutrons and electrons: recent developments in Phenix. Acta Crystallographica Section D Structural Biology. 2019;75: 861–877. doi:10.1107/S2059798319011471

66. Emsley P, Lohkamp B, Scott W, Cowtan K. Features and development of Coot. Acta Crystallographica Section D Biological Crystallography. 2010;66: 486–501. doi:10.1107/S0907444910007493

67. Afonine P, Grosse-Kunstleve R, Echols N, Headd J, Moriarty N, Mustyakimov M. Towards automated crystallographic structure refinement with phenix.refine. Acta Crystallographica Section D Biological Crystallography. 2012;68: 352–367. doi:10.1107/S0907444912001308

68. Williams C, Headd J, Moriarty N, Prisant M, Videau L, Deis L. MolProbity: More and better reference data for improved all-atom structure validation. Protein Science. 2018;27: 293–315. doi:10.1002/pro.3330

69. Young J, Westbrook J, Feng Z, Sala R, Peisach E, Oldfield T. OneDep: Unified wwPDB System for Deposition, Biocuration, and Validation of Macromolecular Structures in the PDB Archive. Structure. 2017;25: 536–545. doi:10.1016/j.str.2017.01.004

70. Meng EC, Goddard TD, Pettersen EF, Couch GS, Pearson ZJ, Morris JH, et al. UCSF ChimeraX: Tools for structure building and analysis. Protein Sci. 2023;32: e4792. doi:10.1002/pro.4792

71. Tóth L, Kele Z, Borics A, Nagy LG, Váradi G, Virágh M, et al. NFAP2, a novel cysteine-rich anti-yeast protein from Neosartorya fischeri NRRL 181: isolation and characterization. AMB Express. 2016;6: 75. doi:10.1186/s13568-016-0250-8

72. Hallgren J, Tsirigos KD, Pedersen MD, Armenteros JJA, Marcatili P, Nielsen H, et al. DeepTMHMM predicts alpha and beta transmembrane proteins using deep neural networks. bioRxiv; 2022. p. 2022.04.08.487609. doi:10.1101/2022.04.08.487609

73. Petersen TN, Brunak S, von Heijne G, Nielsen H. SignalP 4.0: discriminating signal peptides from transmembrane regions. Nat Methods. 2011;8: 785–786. doi:10.1038/nmeth.1701

74. Mirdita M, Schütze K, Moriwaki Y, Heo L, Ovchinnikov S, Steinegger M. ColabFold: making protein folding accessible to all. Nat Methods. 2022;19: 679–682. doi:10.1038/s41592-022-01488-1

75. Zhang Y, Skolnick J. TM-align: a protein structure alignment algorithm based on the TM-score. Nucleic Acids Research. 2005;33: 2302–2309.

76. Csardi G, Nepusz T. The igraph software package for complex network research. InterJournal Complex Systems. 2006;1695: 1–9.

