## Supplementary Figures for "ZAvrs: Crystal structures of *Zymoseptoria tritici* avirulence effectors define two new fungal effector families"

Supporting Information

Supporting Figures (S1-S7 Fig)

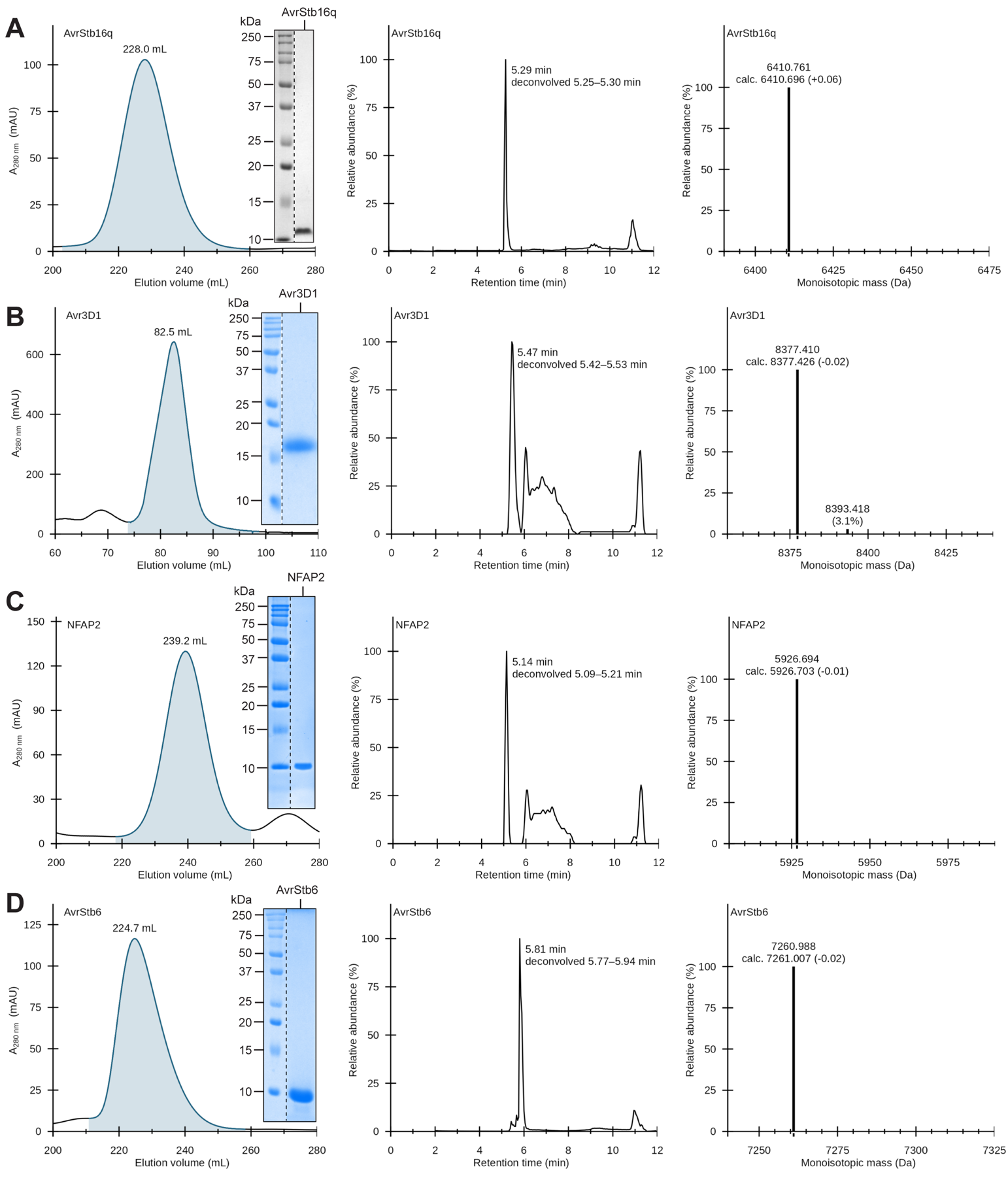
**S1 Fig. Purification and intact mass analysis of recombinant (A) AvrStb16q, (B) Avr3D1, (C) NFAP2 and (D) AvrStb6.** From top to bottom: **(Left)** Size-exclusion chromatograms showing elution volume against absorbance at 280 nm for each protein (HiLoad Superdex 75 26/600 was used for AvrStb16q, NFAP2 and AvrStb6, and HiLoad Superdex 75 16/600 was used for Avr3D1). The elution volume at each peak maximum is given, and the shaded region marks the fractions that were pooled. The inset shows Coomassie Blue stained SDS-PAGE of each protein, stained with, with molecular weight markers in kDa. Dotted lines mark where non-adjacent lanes from the same gel were joined. **(Centre)** LC-MS chromatograms of the purified proteins. The retention time of the main peak is given, along with the time window over which spectra were deconvolved. **(Right)** Deconvolved intact mass spectra. Each panel gives the observed monoisotopic mass, theoretical mass was calculated for construct post cleavage with NT*-HRV-3C with all disulfide bonds formed, and the difference between them is given in brackets. The observed and calculated masses are 6410.761 and 6410.696 Da for AvrStb16q (+0.06 Da), 8377.410 and 8377.426 Da for Avr3D1 (-0.02 Da), 5926.694 and 5926.703 Da for NFAP2 (-0.01 Da), 7260.988 and 7261.007 Da for AvrStb6 (-0.02 Da).

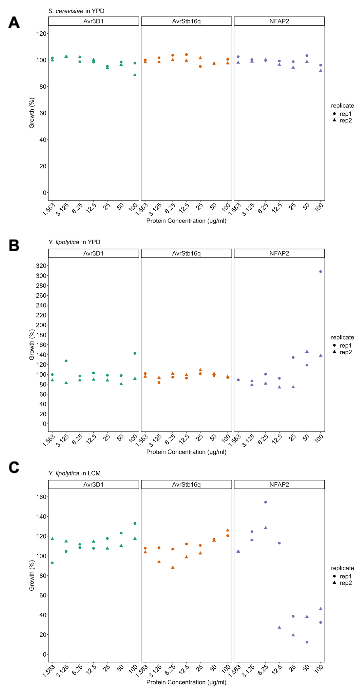
**S2 Fig. Yeast growth assays in the presence of Avr3D1, AvrStb16q or NFAP2. (A)** Growth of *S. cerevisiae* in YPD media **(B)** Growth of *Y. lipolytica* in YPD media **(C)** Growth of *Y. lipolytica* in LCM media. Yeasts were grown for 24 h at 30 ºC with 2-fold dilutions (100–1.563 µg/mL) of pre-purified Avr3D1 (green), AvrStb16q (orange), or NFAP2 (purple) protein. Assays were performed with three technical replicates and two biological replicates (rep1 and rep2). Untreated yeast was considered 100% growth, and all readings were background subtracted from measurements of wells containing media alone.

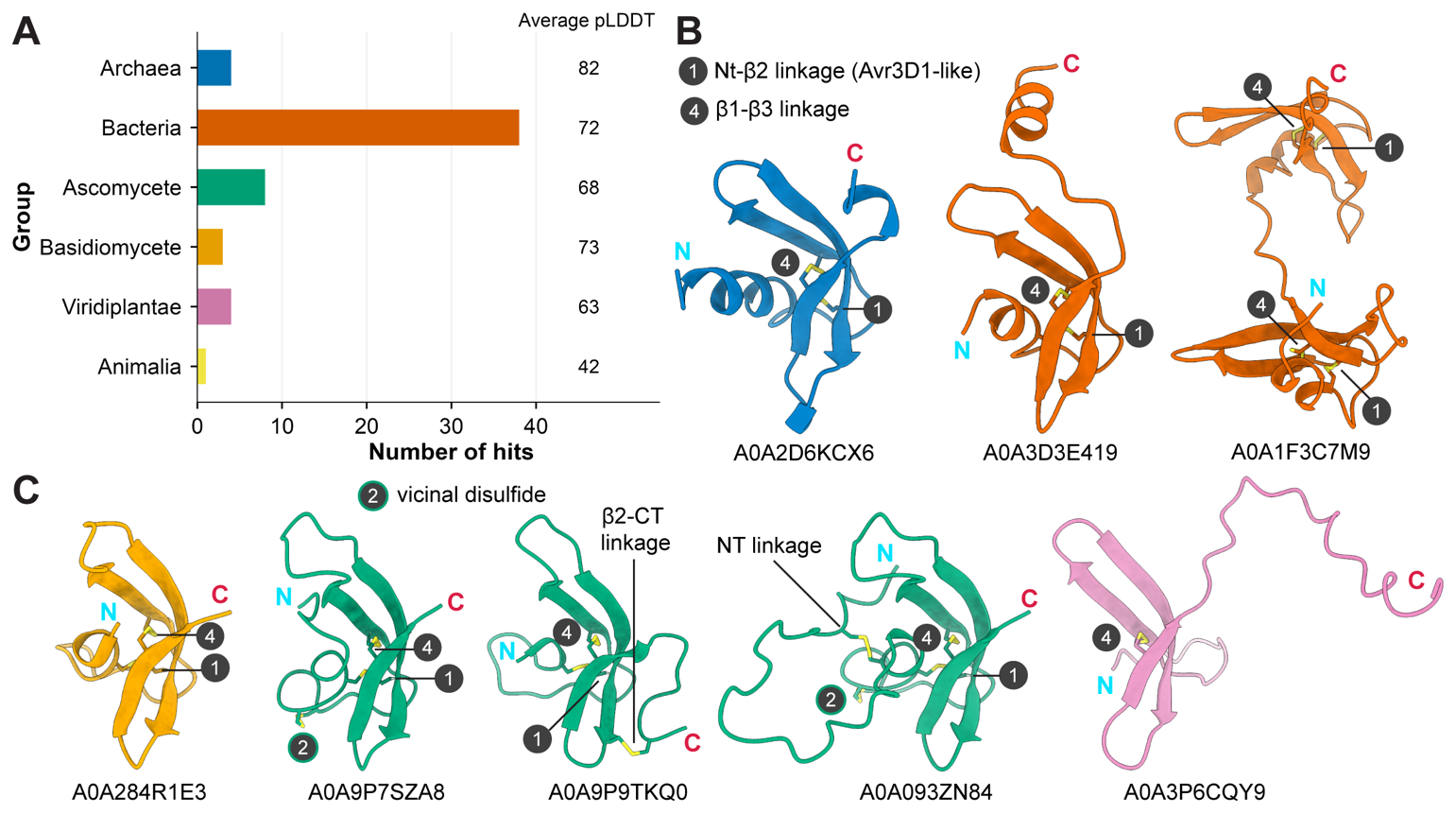
**S3 Fig. Foldseek hits against AFDB identify predicted structures with components of the ZAvr1 fold that are found in bacteria, archaea and eukaryotes.** **(A)** Structural homologues of Avr3D1 and AvrStb16q in the AlphaFold Protein Structure Database (AFDB), identified with Foldseek (TM-align mode, TM-score ≥ 0.5). Bars show the number of hits in each taxonomic group, and the numbers on the right give the mean pLDDT of the hits in that group. **(B)** Representative predicted structures from archaea (blue) and bacteria (orange), labelled with their UniProt accessions. Each share two disulfides with the ZAvr1 fold: disulfide 1, which links the N-terminal region to β2 as in Avr3D1 (Nt-β2 linkage) and disulfide 4, which links β1 to β3. The bacterial protein, A0A1F3C7M9 contains two ZAvr1-like domains in tandem. **(C)** Representative predicted structures from Basidiomycota (yellow), Ascomycota (green) and Viridiplantae (pink). Several carry disulfides not found in Avr3D1 or AvrStb16q. These include a vicinal disulfide between adjacent cysteines (green outline, similar to NFAP2), a bond linking β2 to the C-terminal region (β2–CT linkage) and a bond in the N-terminal region (NT linkage). A0A3P6CQY9 from Viridiplantae has only disulfide 4 in common. Structures are coloured by taxonomic group as in **(A)**. Disulfide bonds are shown as yellow sticks and numbered as in **Fig 2.**

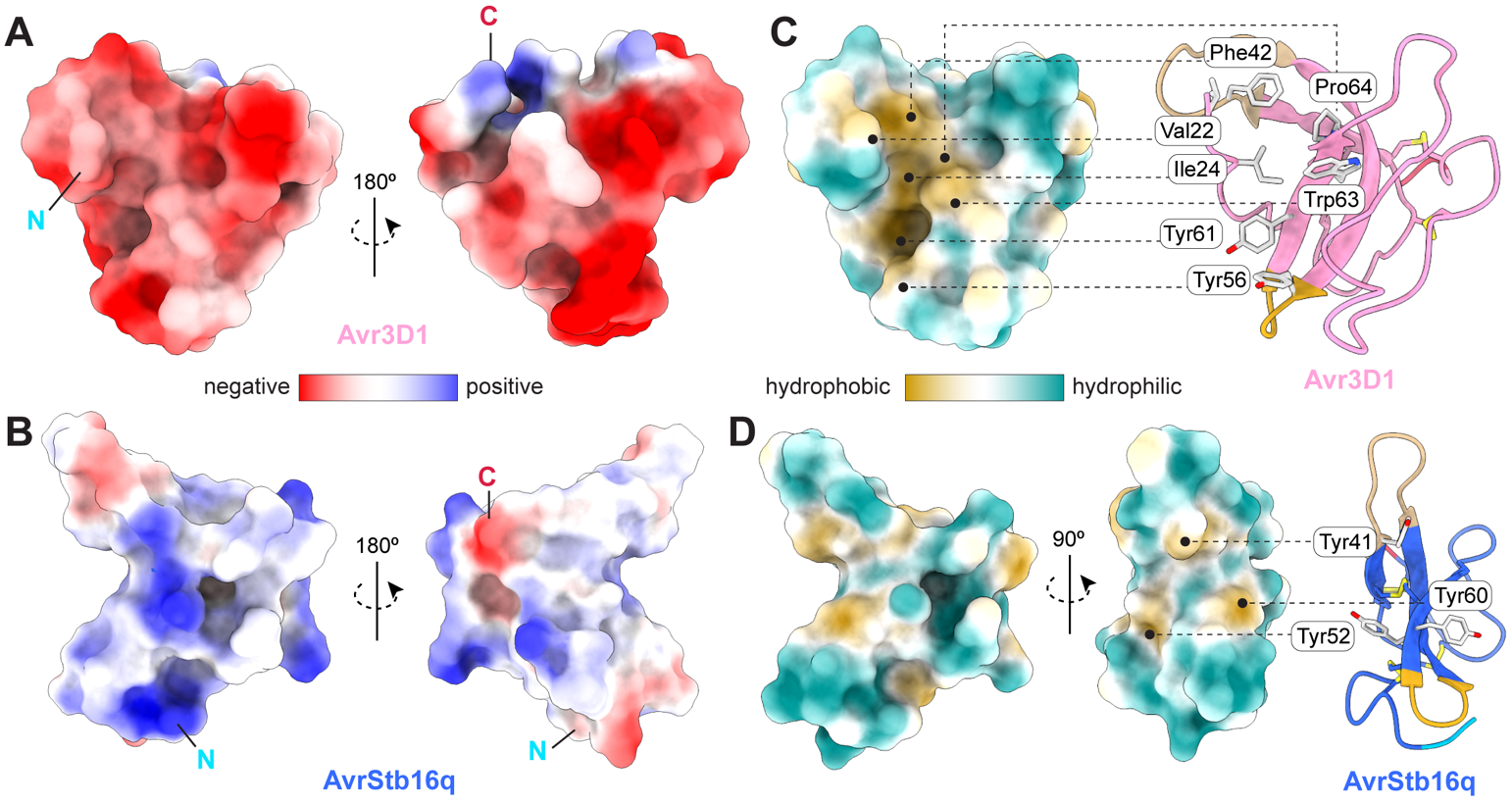
**S4 Fig. Avr3D1 and AvrStb16q differ in surface charge and hydrophobicity despite sharing a fold.** **(A, B)** Coulombic electrostatic potential on the molecular surfaces of the crystal structures of **(A)** Avr3D1 and **(B)** AvrStb16q. Each protein is shown in two views related by a 180° rotation about the vertical axis. Surfaces are coloured from red (negative) to blue (positive) over [−10 to +10 kcal/(mol·e)] as calculated in UCSF ChimeraX. The surface of Avr3D1 is almost entirely anionic, whereas AvrStb16q carries several cationic patches. **(C)** Molecular lipophilicity potential on the surface of Avr3D1, coloured from goldenrod (hydrophobic) to dark cyan (hydrophilic) as calculated in UCSF ChimeraX. A hydrophobic pocket on the concave face is lined by the side chains of Val22, Ile24, Phe42, Tyr56, Tyr61, Trp63 and Pro64. These residues are shown as sticks on the cartoon to the right, which is coloured as in **Fig 2**. Dashed lines link each residue to its position on the surface. **(D)** Molecular lipophilicity potential on the surface of AvrStb16q, coloured as in **(C)**, in two views related by a 90° rotation about the vertical axis. AvrStb16q has no equivalent pocket. It contains sparse hydrophobic patches that are formed mainly by the exposed side chains of Tyr41, Tyr52 and Tyr60, shown on the cartoon to the right. N and C termini are labelled in each panel.

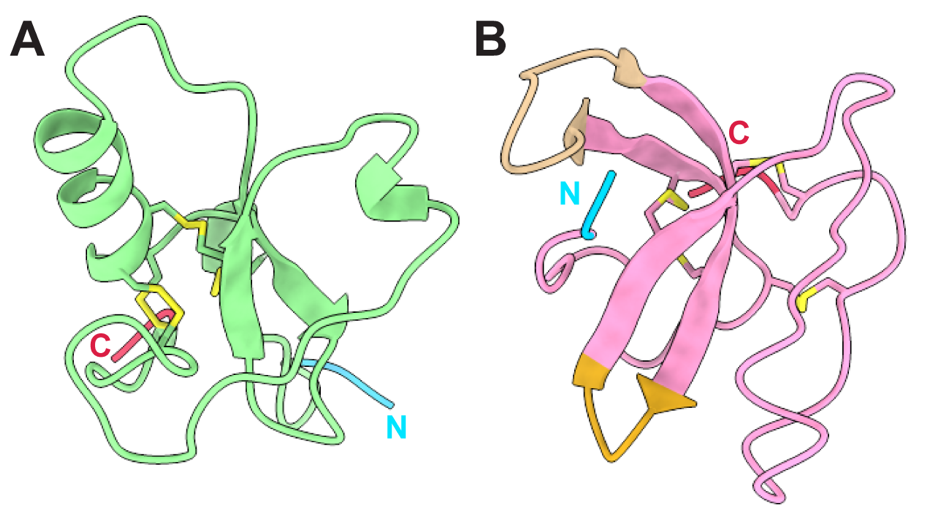

**S5 Fig. The predicted Avr3D1 model used in earlier work differs substantially from the crystal structure. (A)** Predicted structure of Avr3D1 (isoform ST99CH_3D1) used in previous electrostatic analyses [1], generated with trRosetta. **(B)** Crystal structure of Avr3D1. In both panels, disulfide bonds are shown as yellow sticks, and the N and C termini are marked in cyan and red. The two structures are shown in equivalent orientations after superposition. Across a total of 71 Cα atoms, the two structures superpose with an RMSD of 12.7 Å. The predicted model contains α-helical segments that are absent from the crystal structure. Only two of its four disulfides match the experimental structure (Cys30–Cys53 and Cys38–Cys62). The model pairs Cys35 with Cys89 and Cys37 with Cys85, whereas the crystal structure shows Cys35–Cys85 and Cys37–Cys89.

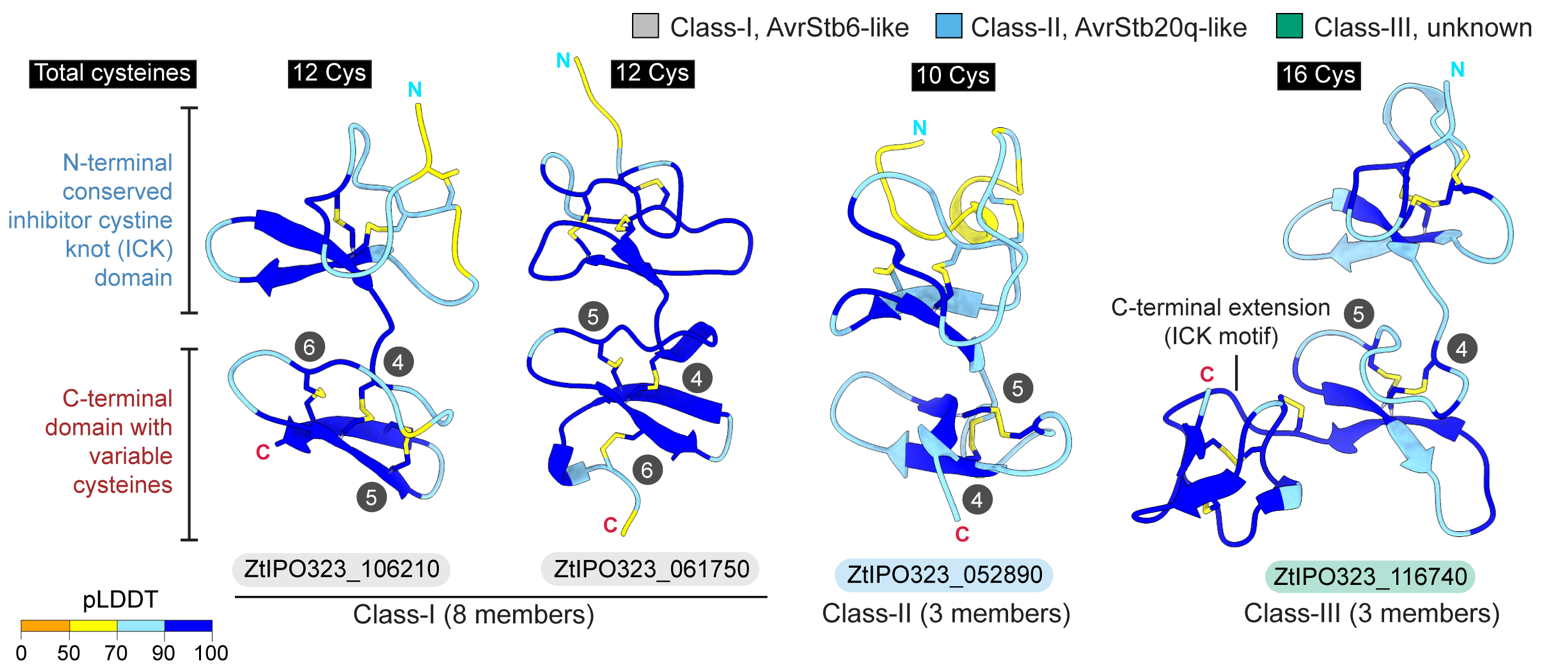
**S6 Fig. Representative predicted structures of the three classes of ZAvr2-like proteins in Z. tritici IPO323.** The figure shows predicted structures of proteins from each class as defined in Fig 4d: Class I (AvrStb6-like): ZtIPO323_106210 and ZtIPO323_061750; Class II (AvrStb20q-like): ZtIPO323_052890; Class III: ZtIPO323_116740. The number of members in each class is given in parentheses. Structures were predicted with Boltz-2 and are coloured by per-residue confidence (pLDDT): dark blue >90, light blue 70–90, yellow 50–70 and orange <50. The total number of cysteines in each mature protein is shown above its structure. All four proteins share a conserved N-terminal inhibitor cystine knot (ICK) domain, but their C-terminal domains differ in cysteine content and disulfide bond patterns. Disulfide bonds are shown as sticks, and the C-terminal disulfides are numbered as in **Fig 4a** (for AvrStb6). The two Class I proteins keep disulfides 4–6, while the Class II and Class III proteins keep only disulfides 4 and 5. Class III proteins also have a C-terminal extension containing another ICK motif. N and C termini are labelled in cyan and red respectively for each structure.

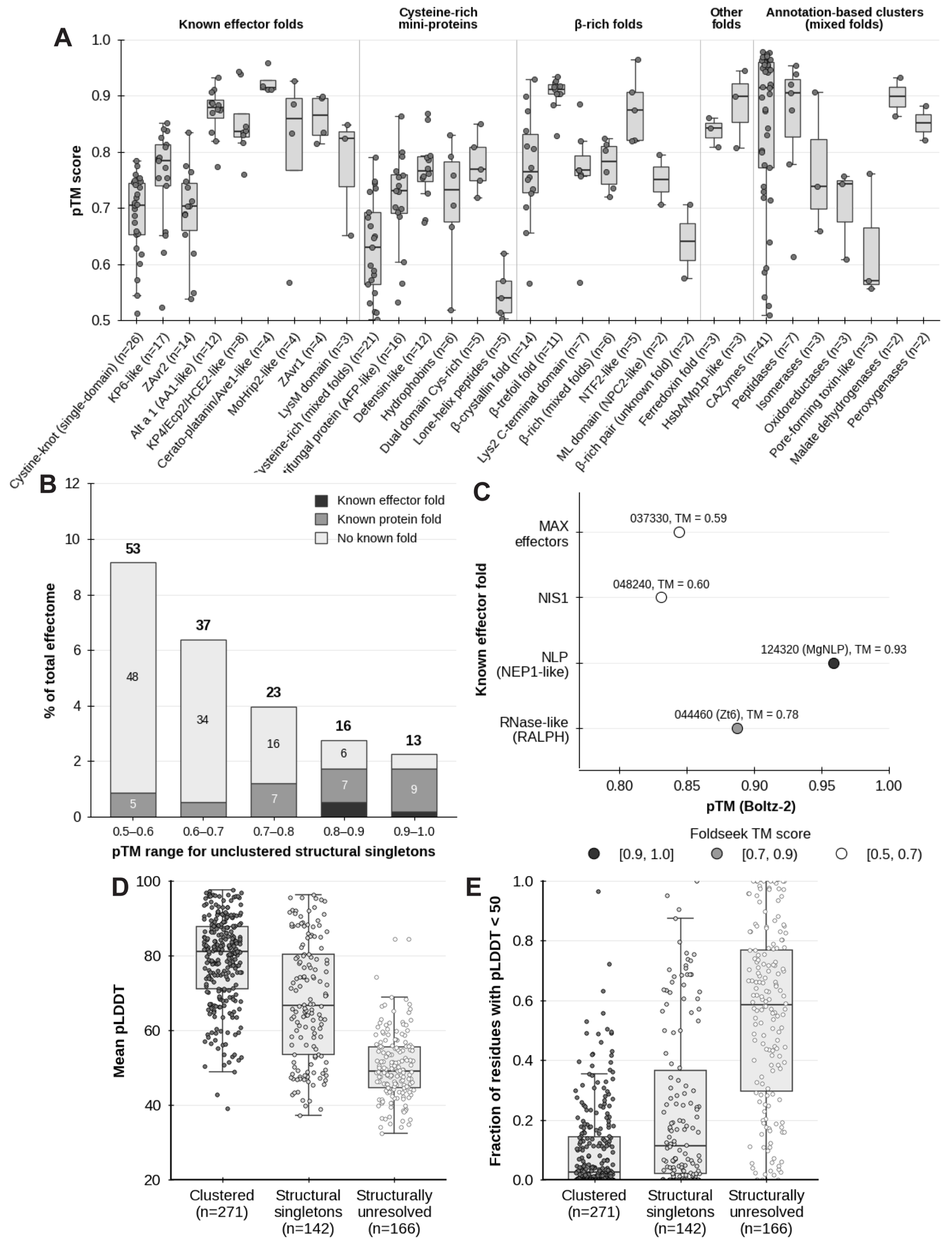

**S7 Fig. Structural classification of the predicted *Z. tritici* IPO323 effectome. (A)** Predicted structure confidence (pTM) of the 271 effectors that were assigned to structural clusters, plotted by cluster. The number of members in each cluster is given in parentheses. Points are individual candidate effectors. Boxes show the median and interquartile range, and whiskers extend to 1.5× the interquartile range. **(B)** The 142 structural singletons (proteins not assigned to any cluster, pTM ≥ 0.5), grouped by pTM. Members of each pTM range are shown as a percentage of the total effectome (n = 579). Bars are divided by their best Foldseek match: a known effector fold (black), a known protein fold (grey), or no known fold (white). Numbers above the bars are total candidate effectors within each pTM range, and numbers within bars are counts for each category. **(C)** The four singletons that match a known effector fold, plotted by their pTM (Boltz-2) against the matched fold. Symbols are shaded by Foldseek TM-score, and labels give the ZtIPO323 gene ID and TM-score. Previously characterised effectors are named in parentheses. **(D, E)** Model confidence for clustered proteins (n = 271), structural singletons (n = 142) and structurally unresolved proteins (pTM < 0.5; n = 166), shown as **(D)** mean pLDDT and **(E)** the fraction of residues with pLDDT < 50. Boxes are as in **(A).**

Supporting Table Legends (S1-S8 Table)

**S1 Table. Crystallisation conditions.** Protein concentration and buffer, crystallisation method, reservoir condition and cryoprotectant for the four crystal forms reported here: AvrStb16q, Avr3D1, and AvrStb6.

**S2 Table. Data collection and refinement statistics.** Diffraction data collection, scaling and merging, refinement and validation statistics for the three structures in S1 Table. All datasets were collected on the MX2 beamline at the Australian Synchrotron with a DECTRIS EIGER 16M detector, integrated with XDS and scaled and merged in AIMLESS. Structures were refined in phenix.refine and validated with MolProbity. Merging statistics are for the overall dataset.

**S3 Table. Structural homologues of Avr3D1 and AvrStb16q in the AlphaFold Database.** The 58 AFDB50 hits recovered by Foldseek using the Avr3D1 and AvrStb16q crystal structures as queries, with the taxonomic group, species, target length, molecular weight, cysteine count and AlphaFold global pLDDT of each hit. These are the data plotted in **S3a Fig.**

**S4 Table. Charge-changing substitutions among Avr3D1 isoforms.** The 32 substitutions and terminal insertions that distinguish the Avr3D1 isoforms from the IPO323 reference, each assigned to the concave (21) or convex (11) face of the fold, with the change in formal charge relative to Avr3D1, the isoforms carrying it and their avirulence category, and whether the position is shown in **Fig 3B**. Positions marked with an asterisk were excluded from the surface-charge analysis.

**S5 Table. Net charge change per Avr3D1 isoform, by face and histidine protonation state.** Summed charge difference relative to Avr3D1 across the concave and convex faces for each of the 11 isoforms, with their avirulence category. Because the protonation state of histidine can vary with the pH of the apoplast, totals are given twice: treating histidine as singly protonated (+1) and as neutral (0). The ranking of isoforms is unchanged between the two treatments.

**S6 Table. DALI structural hits for AvrStb6.** The 60 hits returned by a DALI search of the Protein Data Bank with the AvrStb6 crystal structure, in the order plotted in **Fig 1B**. For each hit: PDB identifier, Z-score (2.0 to 4.7), r.m.s.d., number of aligned residues, length of the hit, sequence identity to AvrStb6, the DALI description, the SCOPe superfamily and the functional class of toxin.

**S7 Table. Structural clustering of the *Zymoseptoria tritici* IPO323 predicted effectome.** All 579 predicted effectors, grouped by structural cluster. Effectors fall into three groups: 271 clustered into 31 structural clusters, 142 structural singletons (pTM ≥ 0.5 with no partner above TM 0.5) and 166 structurally unresolved (pTM < 0.5, not drawn in the network). Clusters are assigned to five supergroups: known effector folds, cysteine-rich mini-proteins, β-rich folds, annotation-based clusters of mixed fold, and other folds. For each effector the table gives the pTM of its best Boltz-2 model and. whether that model was templated, mean pLDDT, mature and model length, cysteine count and proportion, the fold annotation, the best structural match with its database and TM-score, and, for clusters built around a solved effector structure, the TM-score to that reference. Characterised effectors are named where a confident identification exists, with the source; tentative identifications based on a partial sequence match are given separately with their percent identity. The seven structural singletons (in bold) flagged as candidate new effector folds are those with pTM ≥ 0.8 and no confident structural match in any database searched.

**S8 Table. Structurally unresolved effectors with deep multiple sequence alignments (MSA).** The 26 structurally unresolved effectors (pTM < 0.5) whose Boltz-2 MSA contains more than 100 unique sequences, with alignment depth and coverage, median identity to the query, model confidence and predicted aligned error (PAE), secondary-structure class, number of confident domains and most distant homologue. Twenty-three are predicted to be largely disordered, defined as at least 40% of residues with pLDDT below 50. The remaining three are well ordered but fall just below the pTM threshold. A shallow alignment is therefore not the reason these models are unresolved.
